# A learnable generalization of pseudobulking for single-cell RNA-seq

**DOI:** 10.64898/2026.12.13.773755

**Authors:** Marko Zolo Gozano Untalan, Jingzhuo Ding, Danilo Vasconcellos Vargas

## Abstract

Single-cell RNA sequencing (scRNA-seq) profiles describe the transcriptomic states of individual cells. Comparing these states reveals differences in transcriptional programs, which shows how cells behave, become diseased, recover and respond to their environment. However, these profiles are noisy, so profile denoising and pseudobulking are routinely used to make them more reliable. Here we present a new way of denoising profiles that combines these approaches: a model-based approach to pseudobulking that uses multiple observations to construct a higher-quality profile. This approach achieves the quality of many-cell pseudobulks from a fraction of the cells. It also gives generally better results in pathway enrichment and differential expression analyses at low cell and donor counts. Our results demonstrate a new kind of model that combines single-profile denoising with multi-profile pseudobulking.

## 1 Introduction

Our understanding of cellular biology has been greatly accelerated by the advent of scRNA-seq technologies[1, 2]. Before them, we were limited to bulk RNA-seq, which offered reliable results but at a lower resolution. Now, with scRNA-seq assays such as 10x Genomics Chromium[3] and Smart-seq2[4], we are able to capture transcriptomic information at single-cell resolution. However, technical noise plagues these profiles[5, 6]; in droplet-based data, much of this noise, including the many zero counts, is consistent with sampling from a small number of captured molecules[7]. This has led to many single-cell denoising and imputation methods, which differ mainly in where they borrow information from. Statistical methods model each gene’s expression, through gene-wise Bayesian shrinkage (SAVER[8]), by identifying likely dropouts and imputing them from similar cells (scImpute[9], DrImpute[10]), or by recovering a low-rank expression matrix (ALRA[11]). Neighbourhood-based methods smooth each cell with similar cells, by diffusion on a cell graph (MAGIC[12]) or by *k*-nearest-neighbour aggregation[13]. Deep generative and autoencoder models reconstruct the profile from a learned latent representation (scVI[14], DCA[15], DeepImpute[16], scScope[17], AutoClass[18]). More recently, foundation models pretrained on large cell atlases learn gene–gene relationships that transfer across datasets, using masked expression modelling (scBERT[19], scGPT[20], scFoundation[21], CellFM[22]), rank-based gene tokens (Geneformer[23], Nicheformer[24]) or protein language model gene embeddings (UCE[25]).

Existing works focus on models or methods that denoise a single-cell profile [26, 27], but several studies show that pseudobulks give more accurate and reliable differential expression results than analysing single cells directly[28– 30], and that treating cells from the same donor as independent replicates inflates false discoveries[31]. As technology advances and labeled pseudobulk groups become easier to annotate and create, we will need models that can use more than one observation to make better predictions. For this reason, we expand the term *pseudobulking* to mean a procedure that takes a set of cell profile observations and creates a single profile that acts as a high-quality representation of the group. Common pseudobulking, which uses the unbiased sum, is then called *sum-pseudobulking*, and the class of methods that trades bias for lower variance via modeling is called *model-pseudobulking*. Metacell methods such as MetaCell[32], SuperCell[33] and SEACells[34] also aggregate cells to reduce noise, but they decide which cells to group by their similarity, whereas model-pseudobulking takes a group defined by experiment design and learns how to combine it.

We therefore present model-pseudobulking as a general framework that fills the gap in between single cell (single observation) denoising / imputation and sum-pseudobulking.

In this article, we develop a modeling framework that allows a model to be trained to ingest an arbitrary number of cells. We trained a model named legion on a dataset composed mainly of blood-derived scRNA-seq profiles and explored its zero-shot performance on several unseen datasets from varying tissues of origin (blood, lung, spleen, etc.).

Our experiments demonstrate that this framework allows us to create a model-based pseudobulking that agrees better with a many-cell reference at lower numbers of cells than the commonly used sum-pseudobulking. Furthermore, it offers a new paradigm for the field in the form of multi-observation pseudobulking models.

## 2 Results

### 2.1 Model-based Pseudobulking

Figure 1 gives an overview of the full pipeline described below.

**Fig. 1.**
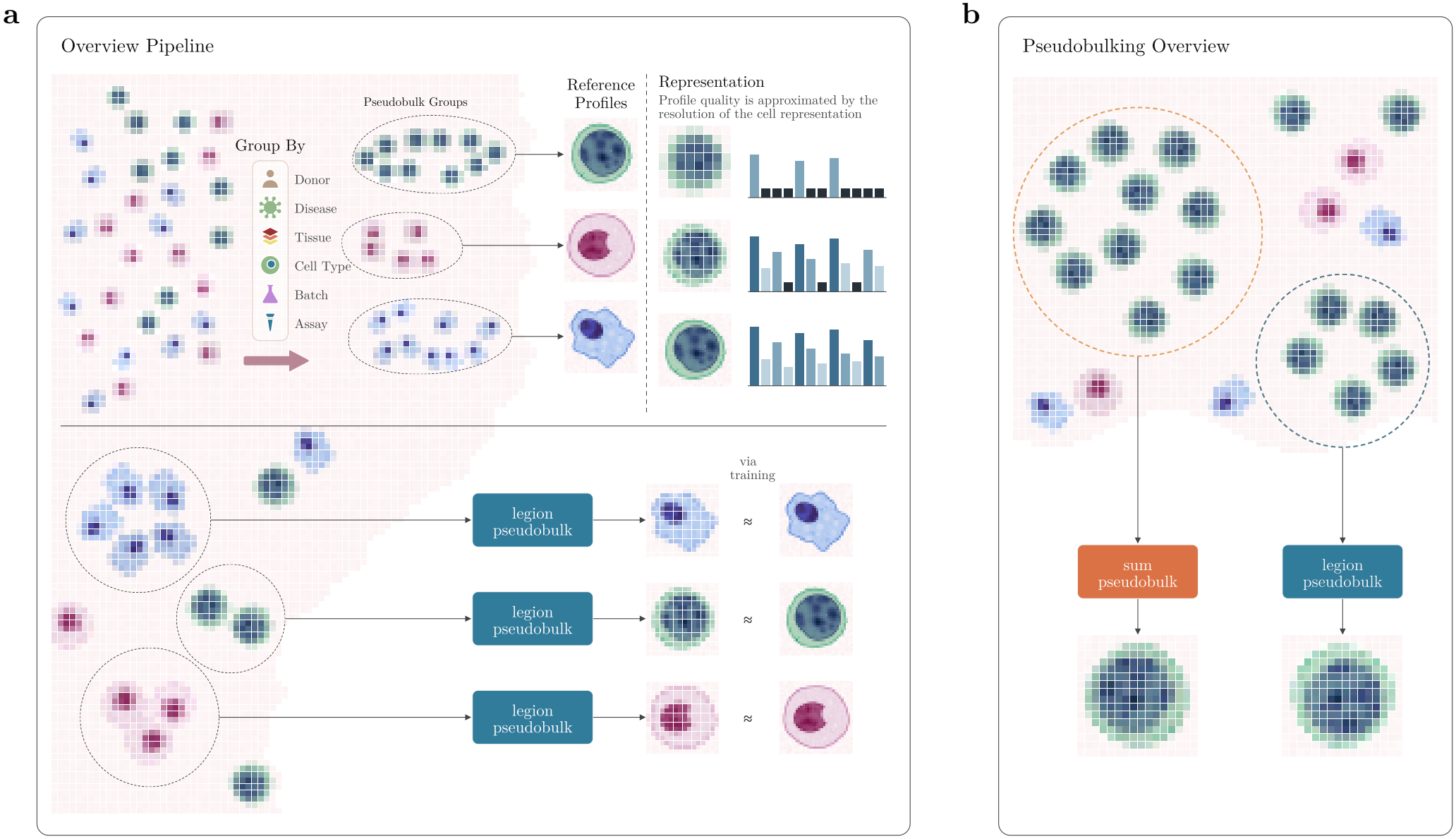
Overview of model-based pseudobulking. **a**, the pipeline. Top: cells are grouped by specified traits into pseudobulk groups, whose sums provide the reference profiles for the respective groups. Bottom: the training objective, which takes an arbitrary number of scRNA-seq profiles and returns a pseudobulk estimate. **b**, comparison of pseudobulking schemes; the goal of model-based pseudobulking is to make pseudobulks at lower cell counts better.

Much research on improving single-cell profiles has relied on reconstructing the original scRNA-seq profile from a downsampled version as the main modeling objective [8, 12, 27]; however, for downstream tasks such as differential expression, aggregating cells into pseudobulks has been shown to give more accurate results than analysing the single-cell profiles directly[28, 29]. Instead, we trained a model to target the many-cell pseudobulk. To form pseudobulk groups, we group cells of matching assay, donor, tissue of origin, cell type, disease, and batch of processing; for each group, we assign the 128-cell (sum) pseudobulk as the reference profile.

While sum-pseudobulking refers to summing the profiles together, model-based pseudobulking or simply model-pseudobulking refers to a more general way of combining several profiles into one. In this research, we introduce legion, which is trained to receive anywhere from a single cell up to 128 cells as input to predict the 128-cell sum-pseudobulk. As such, legion provides a way to make more informed profiles when more than one cell is available.

### 2.2 Legion

legion is based on the transformer architecture to allow it to receive an arbitrary number of cells and train in parallel. This differs from most transformer-based models in the field in that a position in legion contains a profile, instead of a single gene. This configuration allows us to work directly in profile space rather than having to work in a latent space and decode back to profiles. We use embeddings of the profiles as the keys and queries and the profiles themselves as the values. Consequently, output profiles are numerical and continuous in nature, without the need for binning.

We trained legion on a collection of blood datasets along with a subset of tabula sapiens datasets detailed in Section 5.4 and on a selected panel of 1024 genes comprising transcription factors, cytokines, CD-surface markers, and highly variable genes. We group cells into pseudobulk groups of 128 cells each as detailed in Section 5.3, which results in 122,866 groups. Blood tissue pseudobulk groups comprised 97.7% of the total training data.

We then tested legion on several unseen datasets across several tasks and demonstrate its reliability in comparison with sum-pseudobulking. Figure 2 summarizes the differences between legion-pb and sum-pb on the six blood test datasets for the three analyses below: pseudobulking agreement, differential expression and pathway enrichment.

**Fig. 2.**
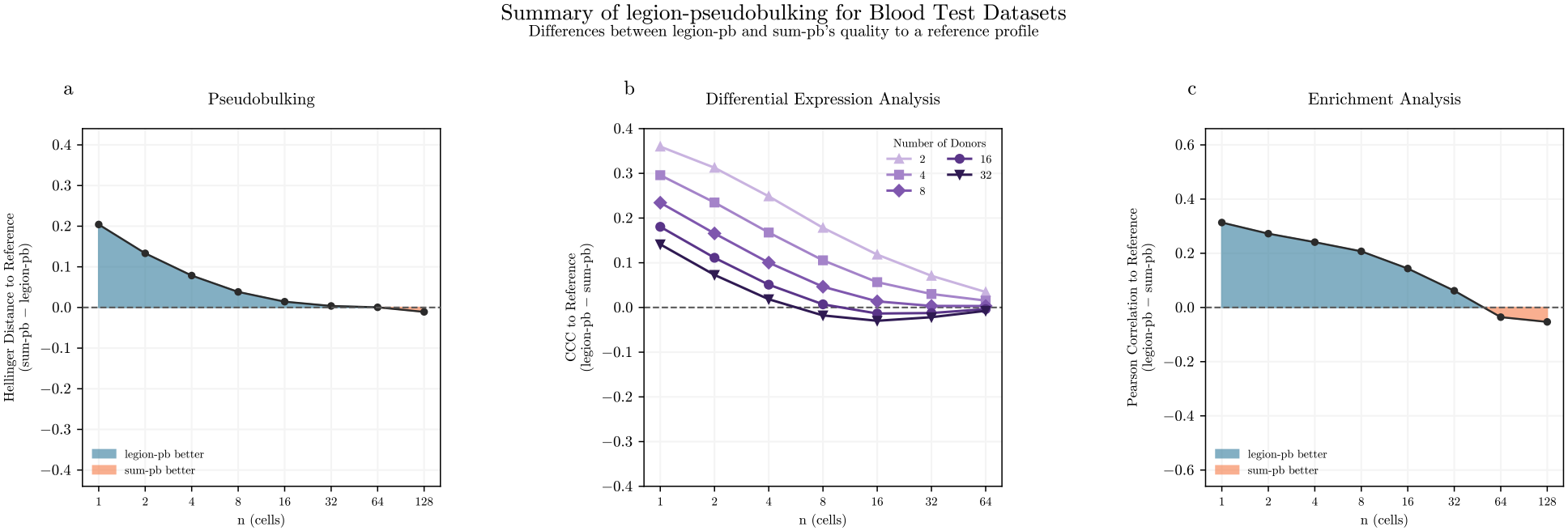
Summary of legion-pseudobulking on the six blood test datasets. Differences between legion-pb and sum-pb against the number of cells *n*, averaged over the blood test datasets; blue (above zero) favours legion-pb, orange favours sum-pb. **a**, Hellinger distance to the 128-cell sum-pb reference (sum-pb *−* legion-pb). **b**, CCC gain on differential expression (legion-pb *−* sum-pb), one line per number of donors *m* (2 to 32, light to dark purple), averaged over the 27 blood cell type pairs. **c**, median Pearson correlation of Hallmark enrichment scores (legion-pb *−* sum-pb). The non-blood counterpart is Figure A1.

### 2.3 Pseudobulking with Zero-shot legion

We compare zero-shot legion-pseudobulking against sum-pseudobulking of the same number of cells, both scored against the 128-cell sum-pseudobulk as the reference profile, on sum-normalized profiles. Two metrics cover different interpretations: Hellinger distance (magnitude-wise, less biased toward high-abundance genes than MSE) and Spearman correlation (rank-based, robust to extreme expression shifts, measuring relative gene order rather than magnitude). Both legion-pb_*n*_ and sum-pb_*n*_ are built from the first *n* of the 128 cells of a group, the same cells whose sum is the reference. Sum-pb_*n*_ is therefore a partial sum of the reference and becomes identical to it at *n* = 128, while legion must reach the reference through its learned transformation of these cells. This overlap favours sum-pb, increasingly so as *n* grows, so the crossover points we report are conservative for legion. Figure 3 shows this for the six blood test datasets; the non-blood tissues are summarized in Figure A1 and shown per dataset in Figures A2 and A3 (Supplementary Note 1).

**Fig. 3.**
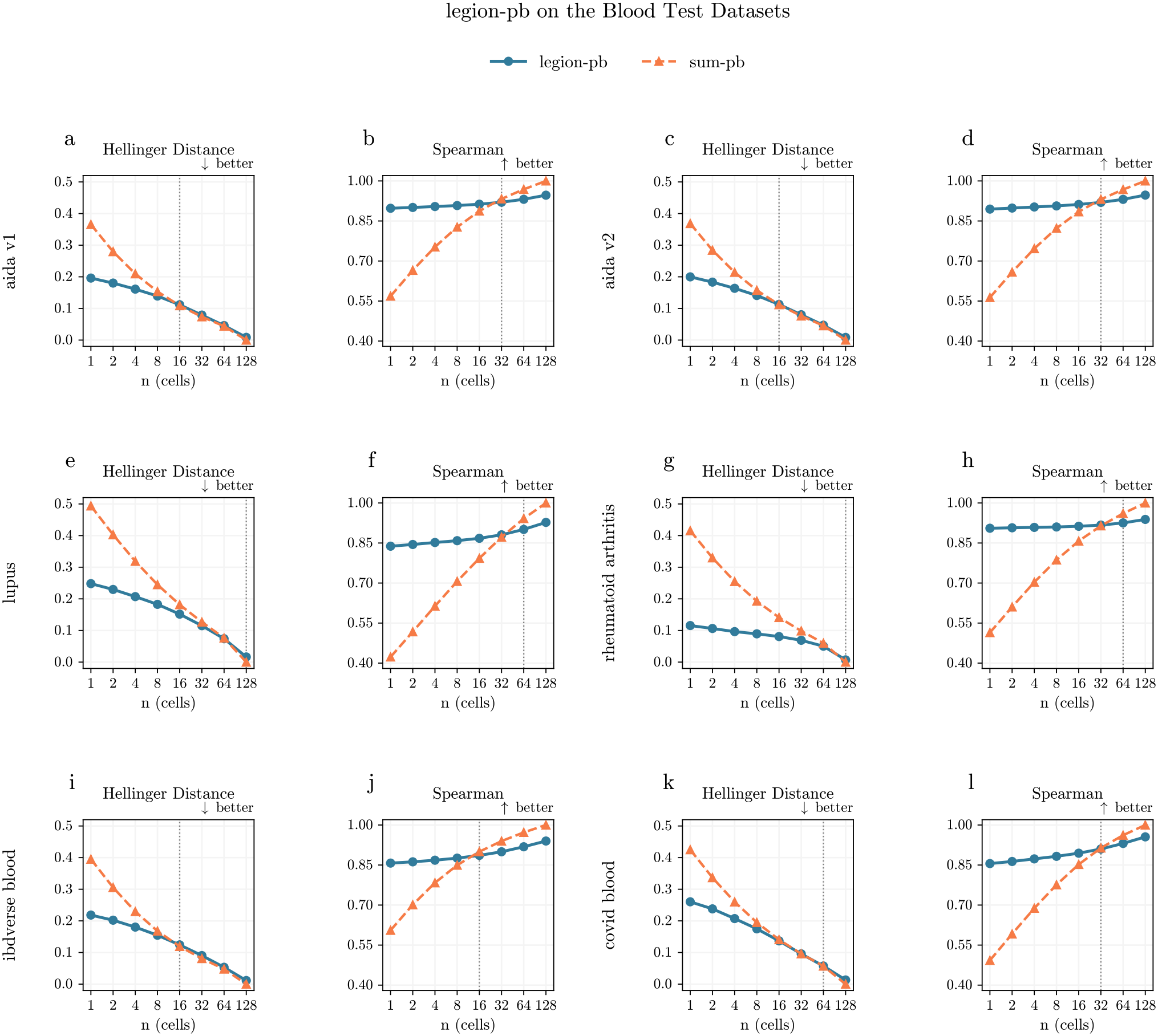
Pseudobulking agreement of legion-pb and sum-pb on the six blood test datasets. Two datasets per row, two panels per dataset (**a, b**: aida v1; **c, d**: aida v2; **e, f** : lupus; **g, h**: rheumatoid arthritis; **i, j**: ibdverse blood; **k, l**: covid blood). Hellinger distance in **a, c, e, g, i, k**; Spearman correlation in **b, d, f, h, j, l**; both to the 128-cell sum-pb reference against the number of cells *n*. Shaded bands are bootstrap 95% confidence intervals of the mean; the dotted vertical line marks the crossover, the smallest tested *n* at which the mean of sum-pb is as good as or better than that of legion-pb (sum-pb equals the reference at *n* = 128 by construction, so a line at 128 means legion-pb is better at every smaller tested *n*).

#### legion-pb outperforms sum-pb on low cell counts

For single-cell observations, legion’s pseudobulks are closer to the reference profile than the ordinary sum-pseudobulk in every test dataset for Spearman correlation and in all but one for Hellinger distance (the exception is `dev immune bone marrow`). Figure 3 and Figures A2 and A3 show line plots of these for varying numbers of cells and mark an estimated crossover point, where sum-pb starts performing as well as or better than legion; the 95% CI is shown as a shaded area around each line. The Spearman metric tended to show the crossover at higher cell counts than Hellinger distance (higher in 8 of 16 datasets, equal in 3, lower in 5), which suggests that legion finds it easier to learn to model the rank of genes robustly than to learn precise magnitudes. The median crossover for Hellinger distance was 16 and for Spearman correlation was 32.

#### On high cell counts

After the crossover point, legion-pseudobulking tends to track slightly behind sum-pseudobulking.

### 2.4 Differential Gene Expression with legion

One of the main uses of the pseudobulk is differential expression (DE) analysis, which has two bottlenecks: the number of cells in a pseudobulk group and the number of donors, which represent the replicates. Since legion is trained mainly on reducing the number of cells for a pseudobulk, we explore DE between pairs of cell types within the same donors. The donors include both healthy and diseased individuals (for example the COVID-19, IBD, lupus and rheumatoid arthritis cohorts); every contrast is between two cell types of the same donors. We use a variety of datasets, from blood to other tissues.

This analysis does not aim to make DE claims about the datasets here, but rather to assess the agreement of DE performed with either scheme ( sum-pb or legion-pb) by running DE with a high number of cells and donors and using those results as the reference. We then perform DE with either scheme using a lower number of cells and donors and measure the agreement of these results with the reference. We use log fold change as the DE result, since the log fold change is the effect size that standard DE methods such as DESeq2[35], edgeR[36], limma-voom[37, 38] and, for single cells, MAST[39] estimate; here we compute it directly from the pseudobulks rather than with these tools (Methods), and use Lin’s concordance correlation coefficient[40] with the reference as the measure of agreement, which we take as the DE agreement. We also perform an attenuation check on the effect size, flagging when the model noticeably underestimates the change; these are described in Section 4.4.

We perform DE on pairs of cell types with a minimum of 16 matched donors, meaning that each donor appears in both cell types. A total of 40 cell type pairs were viable for this analysis across 9 datasets. For cell type pairs with 32 or more donors, we perform a more rigorous DE analysis, where the reference DE is from held-out donors.

Supplementary Figure 1 explains how to read a grid cell, and Supplementary Figures 2–16 show a grid for each cell type pair where each grid cell corresponds to a DE performed with the specified number of cells and donors. Each cell provides a base value, the DE agreement of sum-pb, along with the absolute and relative gains for using legion instead. A positive gain means that it is advantageous to use legion over sum-pb, whereas a negative gain is the opposite. Figure 4 summarizes these grids over the 27 blood cell type pairs; the 13 non-blood pairs are summarized in Figure A4 (Supplementary Note 2).

**Fig. 4.**
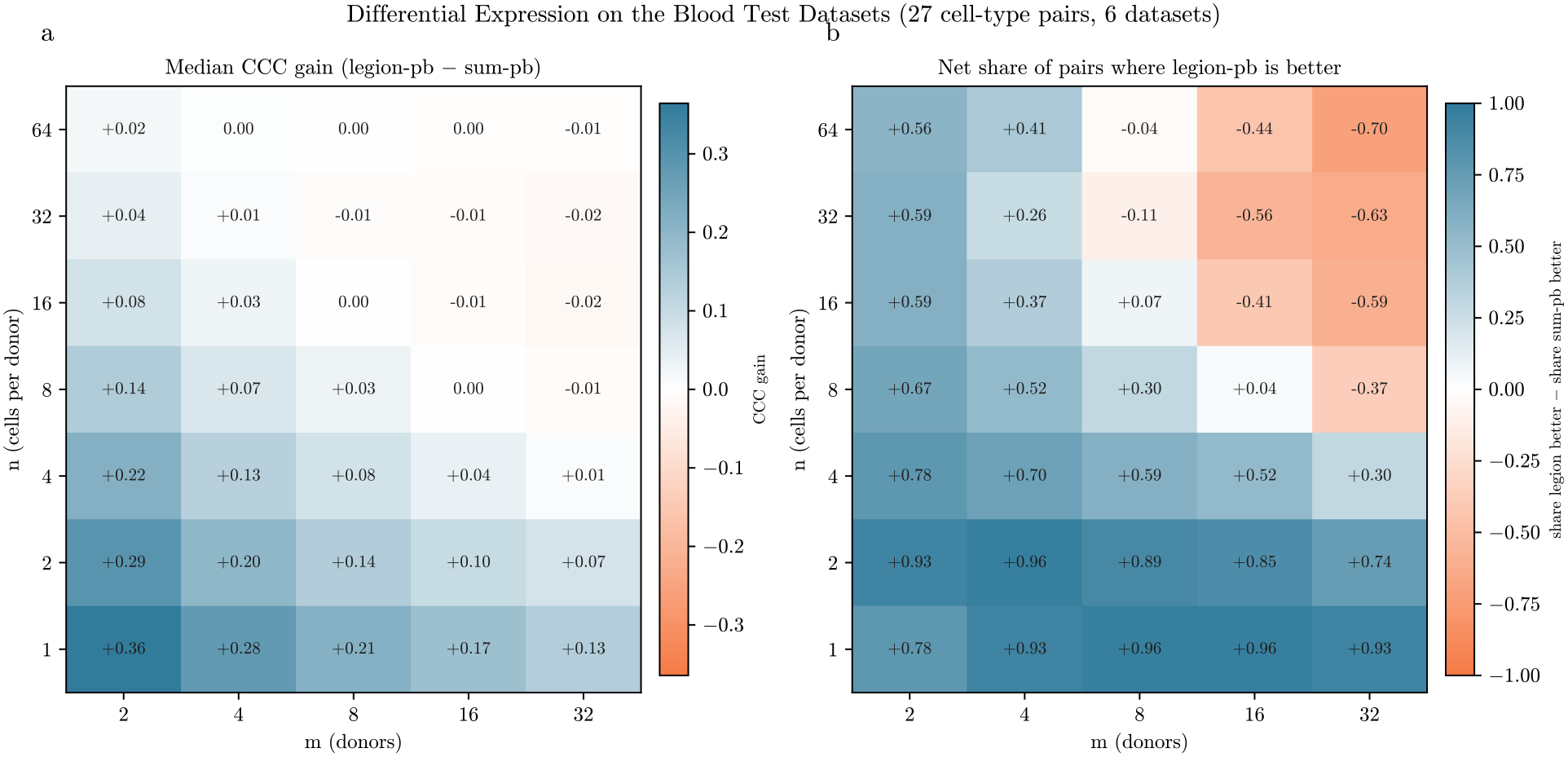
Differential expression agreement on the blood test datasets (27 cell type pairs from six datasets). Each grid cell is a DE run with *n* cells per donor and *m* donors. **a**, median over pairs of the CCC gain (legion-pb *−* sum-pb) relative to the reference DE. **b**, share of pairs where legion-pb is significantly better minus share where sum-pb is significantly better (95% confidence); blue favours legion-pb, orange favours sum-pb. A verdict is significant when the 95% percentile interval of the CCC difference over 150 replicate draws excludes zero; no correction for multiple comparisons is applied. Grid cells averaging fewer pairs than the rest show the pair count in brackets. Per-pair grids are in Supplementary Figures 2–16.

**Advantages in the few-cell and few-donor regime** for blood. legion was trained to pseudobulk a low number of cells into a higher-quality pseudobulk. It was not trained to produce a profile that is representative of different donors (which is the replication axis for this DE), and so there is a limit to how much legion can help along the donor axis. Across the blood pairs (Figure 4b), legion-pb is favoured at 4 or fewer cells for every number of donors, and at every number of cells when there are only 2 or 4 donors. The boundary beyond which sum-pb is favoured runs diagonally, from about 32 cells with 8 donors to 16 cells with 16 donors and 8 cells with 32 donors, roughly where the total number of cells per cell type (*n*× *m*) reaches 256. Beyond this boundary, sum-pb is preferable.

#### In the many-cell many-donor regime

With many cells and many donors, sum-pb catches up, and legion-pb stays close to it: its DE agreement is within a median of 0.82% (mean 1.69%) of sum-pb over all pairs, 0.57% (0.75%) for blood, 1.22% (2.43%) for lung, 2.30% (3.64%) for gut (ileum) and 3.03% (5.62%) for gut (rectum). Since the DE agreement of sum-pb in this regime is about 1.0, a difference of 3% corresponds to an agreement of about 0.97 for legion-pb (Figure 4b).

#### Differences across cell type pairs

On blood, legion-pb is favoured with few cells and few donors for nearly all pairs; the exception is *classical monocyte* vs. *intermediate monocyte* in `ibdverse blood`, two closely related monocyte states. On tissues outside blood (Figure A4), the gains in DE were smaller and concentrated at the smallest numbers of cells and donors, which we attribute to the low representation of these tissues in the training data (2.3% of the training groups). For immune cell types that are well represented in training, the advantage transfers: for *CD4-positive* vs. *CD8-positive alpha-beta T cell* in `lung atlas`, legion-pb is significantly better in 24 of the 28 grid cells. On blood, the effect sizes of legion-pb are on par with those of sum-pb (mean slope against the reference LFC of 0.94 and 0.92, respectively), although 11 of the 27 pairs raise the attenuation flag in some grid cells. Outside blood, legion-pb gives smaller effect sizes than sum-pb (mean slope 0.66 against 0.93, flagged in 11 of the 13 pairs), in line with the smaller DE gains on these tissues.

### 2.5 Single Cell Profile Enhancement and Imputation

Single-cell denoising is an objective for many foundation models because of the known noise and dropouts in single-cell RNA-seq profiles. Here we compare legion to scGPT[20], scFoundation[21], and Geneformer[23] zero-shot on the test datasets. Since these foundation models have different input modalities, we use them as intended as best we can, which includes using their own native gene panels and truncating the output gene panel only to legion’s gene panel for comparison. For legion we provide only a single cell (a cell count of 1), so that it acts like a single-cell denoising model. Additionally, we compare to scVI[14] and MAGIC[12], which are fitted per dataset. For scGPT and scFoundation, we compare by Hellinger distance and MSE to both sum-pb_1_ and sum-pb_128_. For Geneformer, we compare with Spearman correlation to both sum-pb_1_ and sum-pb_128_. Figure 5 shows the blood test datasets; the other tissues are in Figures A5 and A6 (Supplementary Note 3). **To sum-pb**_1_. The native outputs of scGPT and scFoundation obtain the lowest MSE to sum-pb_1_, but this reveals a problem with MSE to sum-pb_1_ as a metric, one rooted in the sparsity of sc-profiles: when a profile is zero-dominated, a near-zero prediction easily has a low MSE. On the Hellinger distance to sum-pb_1_, which takes into account the direction of the profile, these native outputs are no longer the best. Setting these native outputs aside, scVI has the lowest median in most datasets on both MSE and Hellinger distance to sum-pb_1_ (14 and 12 of the 16, respectively), with MAGIC and legion next, and scGPT and scFoundation have the highest values. On Spearman correlation to sum-pb_1_, Geneformer without masking has the highest median in all 16 datasets (for example 0.57 on aida v1, against 0.51 to 0.53 for legion, scVI and MAGIC), with legion, scVI and MAGIC close behind.

**Fig. 5.**
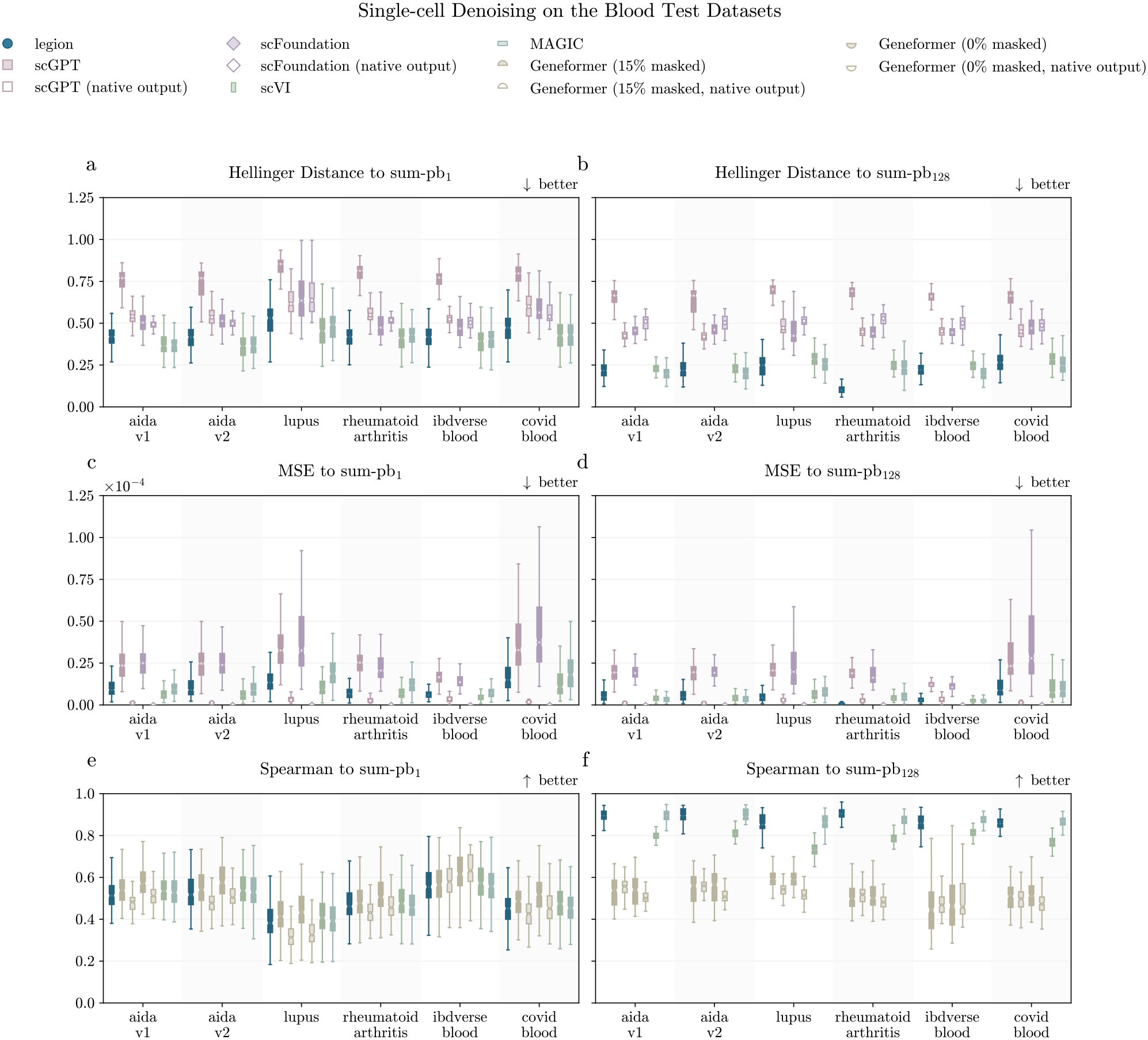
Zero-shot single-cell denoising on the six blood test datasets. legion (given one cell), scGPT, scFoundation, Geneformer (15% and 0% masking), scVI and MAGIC. **a, c, e**: Hellinger distance, MSE and Spearman correlation to the cell itself (sum-pb_1_); **b, d, f** : the same to its 128-cell group (sum-pb_128_). Boxes show the median (notch: approximate 95% confidence interval of the median[41]) and interquartile range; whiskers extend to 1.5 times the interquartile range; outliers are not drawn. Each box summarizes 256 cells per dataset, the first cell of each of 256 pseudobulk groups. Within a row, all methods are scored on the same genes, except the boxes with a light face and white symbol (native output), which score scGPT, scFoundation and Geneformer on their own genes; their MSE is not directly comparable with the other boxes (Methods).

#### To sum-pb_128_

We see that scVI and MAGIC, most notably seen in the Spearman metric, align better with sum-pb_128_ than with sum-pb_1_ (without being explicitly trained to; for MAGIC, it acts like a pseudobulking process via a neighborhood criterion). The ordering changes when the target is the cell’s 128-cell group rather than the cell itself. Geneformer, the best at reproducing the gene ranking of the cell, falls to a median Spearman correlation of 0.43 to 0.61 with sum-pb_128_, whereas legion (0.79 to 0.90) and MAGIC (0.85 to 0.94) stay high. Against sum-pb_128_, MAGIC has the best median in 12 of the 16 datasets on Spearman correlation and in 13 of 16 on Hellinger distance, and legion in the remaining 4 and 3. On the blood datasets legion is competitive with MAGIC, within about 0.03 on both metrics, while on non-blood tissues MAGIC, fitted on each dataset, is very competitive. Reproducing the single cell and approximating its group are therefore different targets: sum-pb_1_ rewards keeping the cell’s own sampling noise, while sum-pb_128_ rewards recovering the group profile. Note that scVI and MAGIC are fitted on the evaluated cells of each dataset, whereas legion is applied zero-shot.

### 2.6 Biological Pathway and Gene Analysis

Biological pathway enrichment analysis, or simply enrichment analysis, serves as a biological validation to delineate hard-to-differentiate cell types, variants, and states and also as a tool for understanding differences in expression.

While differential expression analysis identifies the differences in gene expression, enrichment analysis helps uncover which pathways are involved in the differences[42–44]. Here we do not test a contrast between conditions; instead we score the enrichment of each pseudobulk profile on its own and compare these per-profile enrichment scores with those of the reference. Because of this, we also compared the agreement of Hallmark GSEA[45–47] run with either sum-pseudobulks or legion-pseudobulks relative to a high-cell-count sum-pseudobulk reference. To do this, we use the median Pearson correlation of per-pathway enrichment scores and the mean top-5 pathway overlap, both relative to that same high-cell-count sum-pseudobulk reference, with bootstrap 95% confidence intervals (Section 4.5).

Figure 6 shows the blood test datasets; the non-blood tissues are summarized in Figure A1 (Supplementary Note 4).

**Fig. 6.**
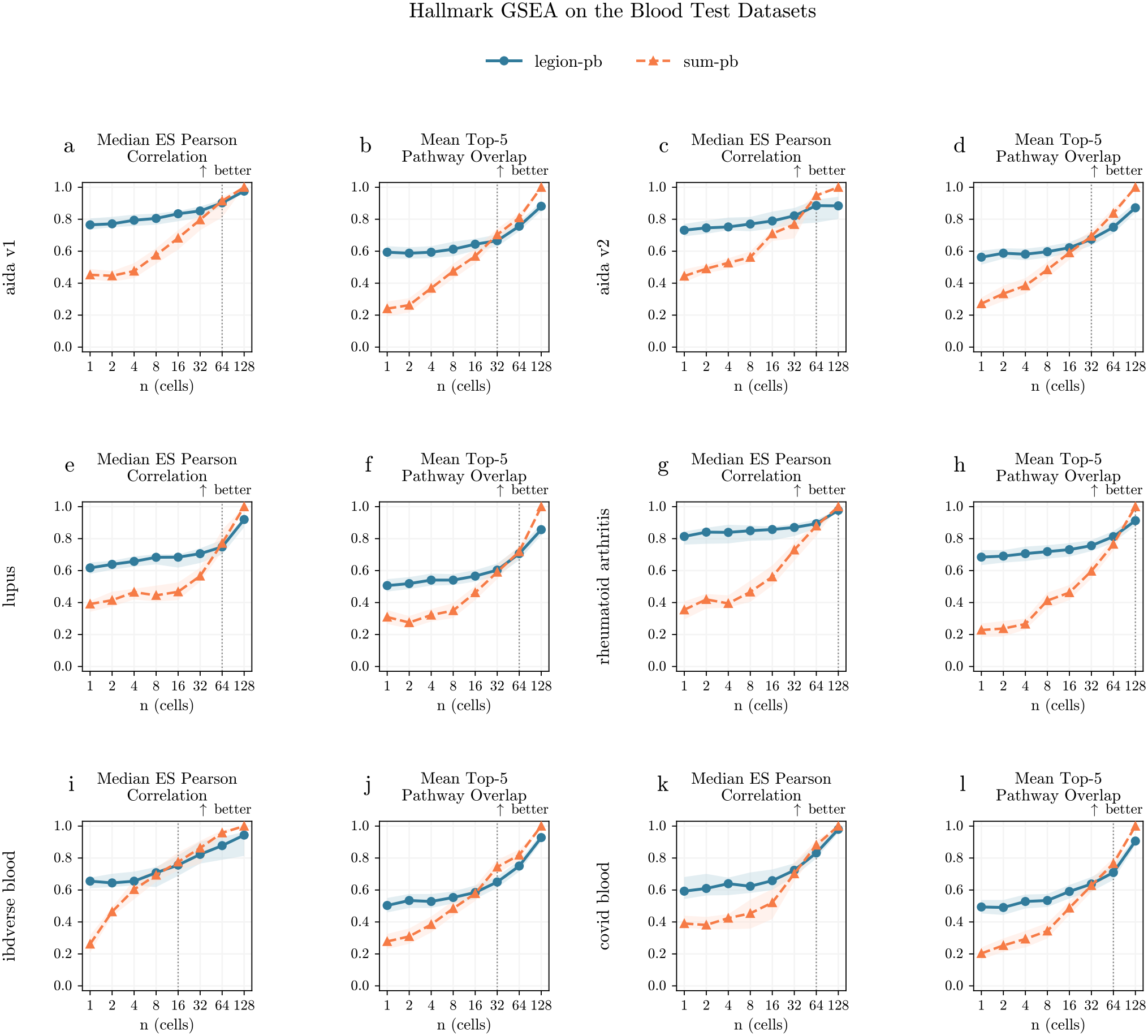
Hallmark GSEA agreement of legion-pb and sum-pb on the six blood test datasets. Datasets laid out as in Figure 3. Median Pearson correlation of per-pathway enrichment scores (ES) in **a, c, e, g, i, k**; mean top-5 pathway overlap in **b, d, f, h, j, l**; both with the 128-cell sum-pb reference against the number of cells *n*. Shaded bands are bootstrap 95% confidence intervals; the dotted vertical line marks the crossover, defined as in Figure 3.

For all test datasets, legion leads in agreement starting from the single-cell case. For the blood datasets, sum-pb becomes as good or better at around 64 cells for the enrichment-score correlation (16 for ibdverse blood, 128 for rheumatoid arthritis) and at 32 to 64 cells for the top-5 pathways (128 for rheumatoid arthritis). For other tissues, the crossover ranges from 4 to 64 cells for the correlation and from 8 to 128 for the top-5 pathways; of these, gut tissue (ileum and rectum) was the most challenging, where sum-pb becomes better at 4–8 cells for the correlation and 16–32 cells for the top-5 overlap. More detailed and nuanced results are found in Figure 6 and Figures A7 and A8 where they show the median Pearson correlation of per-pathway enrichment scores with the 128-cell sum-pb reference and compare both schemes of pseudobulking.

## 3 Discussion

In this research, we have identified a gap for *model-based pseudobulking*, which makes higher-quality profiles from multiple observations rather than from just a single observation. Moreover, we have trained a model called legion on this framework and demonstrated that, at low numbers of cells, it agrees better with a many-cell reference than a normal sum-pseudobulk of the same cells.

We have shown that the model, trained on mostly blood tissue, has generalized well into other blood datasets. Even when given a single cell, it approximates the cell’s 128-cell group more closely than scGPT, scFoundation and Geneformer applied zero-shot, on Hellinger distance and Spearman correlation in all 16 test datasets. By performing extensive analyses involving scRNA-seq profile denoising and downstream tasks such as differential expression analysis and pathway analysis, we show that model-based pseudobulking may increase the reliability of pseudobulking when few cells or few donors are involved. We believe that scaling the training data beyond blood, where the gains were smaller, together with future model improvements, will build on the potential this current model has shown.

The central contribution of this research is therefore demonstrating that a multi-observation input model is a promising next step for this field.

The advantage of legion is concentrated where sum-pseudobulks are weakest. Against the 128-cell reference, legion-pb agrees better than sum-pb up to a median of 16 cells for Hellinger distance and 32 cells for Spearman correlation; in blood DE, it is favoured until the total number of cells per cell type reaches roughly 256; and in pathway enrichment it leads at a single cell in every test dataset. Beyond these points sum-pb catches up, as it must, since it converges to the reference by construction. Model-pseudobulking is therefore most useful where only a few cells per donor are available, such as rare cell types, small samples or cohorts with few donors, while sum-pseudobulking remains the better choice when cells are plentiful.

### Beyond blood

legion was trained almost entirely on blood, yet on the non-blood datasets it still leads sum-pb at low cell numbers for pseudobulk agreement and pathway enrichment. For DE, the advantage carried over most clearly for immune cell types that are well represented in the training data, such as CD4- and CD8-positive T cells in the lung atlas, with smaller gains for other cell types. Expanding the training data to more tissues is therefore a natural way to extend these gains beyond blood.

### The single cell or the group as the target

Our denoising comparison also bears on how such models should be trained. Geneformer reproduces the gene ranking of the input cell best, yet it agrees least with the cell’s 128-cell group, whereas scVI and MAGIC, which share information across similar cells, and legion, which was trained on the group target, agree well with it. A model that reconstructs the observed single cell is rewarded for reproducing that cell’s sampling noise along with its signal. Taking into account the reliability of these simple methods, we hypothesize that the many-cell sum-pseudobulk is a better training objective than the current corrupt-then-recover single-cell objectives; testing this directly, by training otherwise identical models on the two objectives, is left for future work. legion uses the transformer architecture where each position is a cell rather than a gene, while useful as shown, does transfer the encoding logic to the encoding head at each position. This increases the computational load especially with the sheer number of genes (around 20,000) which is why we had to limit to around 1024. In future iterations, it will be interesting to observe the effects of expanding this to the full human transcriptome.

### Future Work

This framework provides a natural extension by virtue of the modularity of its components. The overarching cross-attention transformer-like architecture uses one cell observation per position. For each position, the drift vector (Section 4.6.1) acts as a denoiser at the scale of a single cell. This is where scRNA-seq profile denoising models can be placed and improved by the aggregation vector’s support for more information. Other natural avenues of improvement are scaling the data and the architecture to enable models that are useful for tissues other than blood. Also, given the limited availability of rich datasets with varied diseases, datasets designed with better pseudobulk groups in mind may help the model generalize better.

## 4 Methods

### 4.1 Model-based Pseudobulking Analysis

We expand the definition of pseudobulking into the process of taking a set of *n* scRNA-seq profiles *X* = {*x*_1_, *x*_2_, …, *x*_*n*_} and producing a profile *p*. The common pseudobulking is a case where *p* is the sum of the profiles in *X* and hence, we call it *sum-pseudobulking*. In the same way, we extend the term to model-pseudobulking to mean using a model to produce the pseudobulk.

When we have a high number of available cells to pseudobulk, the sum-pseudobulk provides a high quality profile that can be used for downstream tasks. The goal of model-pseudobulking is to produce a model-pseudobulk that matches a high-quality sum-pseudobulk from far fewer cells. We evaluate this on up to 2,048 pseudobulk groups of 128 cells per test dataset (84 to 2,048), and report the mean over groups with a 95% confidence interval from 1,000 bootstrap resamples of the groups[48].

### 4.2 Profile Metrics

We use several metrics to compare profiles. For the pseudobulking agreement analysis, at most 2,048 groups are used per test dataset.

Hellinger distance[49] is used to quantify the global distributional discrepancy between two sum-normalized-profiles. It provides a bounded metric from 0 to 1 where 0 means the two profiles are equal. For two sum-normalized profiles *p, q* ∈ ℝ^*G*^ over *G* ∈ ℕ genes,

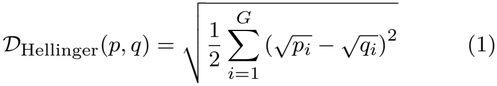

The Spearman correlation between two profiles *p* and *q* measures the alignment of the rank ordering between the two profiles and provides us a measure of the preservation of relative gene expression where 1 represents perfect preservation,−1 means anti-correlation and 0 means no correlation. The Spearman correlation between the ranks of the profiles, *R*[*p*] and *R*[*q*],

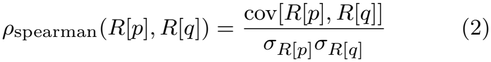

which is also the Pearson correlation between the ranks *R*[*p*] and *R*[*q*].

### 4.3 Single-cell Denoising Analysis

We compare legion to five other methods: the foundation models scGPT[20], scFoundation[21] and Geneformer[23], and scVI[14, 50] and MAGIC[12]. The inputs and outputs of the foundation models all differ, so we detail in this section how we processed the data to make comparisons possible. In general, we follow each model’s input scheme as close as possible, which involves using a gene panel that is larger than legion’s own gene panel, and truncating the output to genes in legion’s gene panel.

#### scGPT

The input to scGPT is a per dataset highly variable genes (HVG) and so we chose a panel of 2500 genes to match its realistic usage. legion’s 1,024-gene panel was designed to be part of these input genes, but only 1,014 of its genes are in scGPT’s vocabulary. The remaining genes were chosen per dataset by the variance of the raw counts per gene. The exact split varies with the dataset, because not every panel gene is measured in every dataset: between 984 and 1,017 panel genes enter the 2500-gene set, and the remainder is filled by variance.

We use scGPT’s native input convention of 51 expression bins. A profile’s non-zero counts are binned 1-50 by the quantiles of the profile’s own non-zero values, a ‘<cls>’ token is prepended. Only the genes with a non-zero count in the profile are given as input tokens, as in scGPT’s pretraining, which used expressed genes only. Genes with a zero count are left out of the input.

The decoder’s output (a continuous value in bin space) is converted back to a count-like scale by linear interpolation against the same profile’s own bin-boundary values, then clipped at 0. This is done so as not to distort the quantile-flattened outputs’ scores on Hellinger distance and MSE. The output is then truncated to legion’s gene panel. The output is read from scGPT’s masked-value-prediction head (MVC), which predicts a value for every gene of the 2500-gene set from the `<cls>` cell embedding and that gene’s embedding, so genes that were not input tokens are also predicted.

#### scFoundation

The architecture of scFoundation is designed to have the whole transcriptome (19,264 gene vocabulary) as the input. We follow its native read-depth condition input design directly: counts are placed into the full 19,264-gene vector (genes with no match in a profile are defaulted to 0), depth-normalized and log transformed with a pseudocount of one for stability (log(1+count*/*total ×10^4^)) and concatenated with two scalar tokens, *S* and *T* . *S* is the sequencing depth token *S* = log_10_(max(total, 1)) and *T* is the target-depth token *T* = *S* + log_10_(128). *T* instructs the model to denoise towards the depth of a 128-cell-equivalent profile. The output is truncated to legion’s gene panel afterwards.

#### Geneformer

The input to Geneformer is a rank-value encoding per gene which is obtained by dividing a gene’s expression by the gene’s own precomputed corpus median, and the resulting values are sorted descending into a token sequence with a <cls> token prepended and a <eos> token appended. Genes present in this sequence carry their rank “for free”, but genes we want to be scored instead occupy masked token slots, allowing Geneformer’s masked-LM head to assign a softmax probability. We report two variants: one that mimics training with a 15% masking rate and one with 0% masking. An observed-but-free panel gene’s score is 1 + count*/*(obs max + *ϵ*) is always greater than 1, so it ranks above every masked prediction, which is rescaled into 0 to 1 by its own batch’s max probability. An unmasked, never-observed panel gene scores 0.

#### Genes scored

Within one row of the denoising figures every method is scored on the same genes, using its whole predicted profile renormalized to sum to one over those genes. For the Hellinger distance and MSE rows these are the genes of legion’s panel that are measured in the dataset and are in the vocabularies of both scGPT and scFoundation (984 to 1,017 genes, depending on the dataset). For the Spearman row they are the panel genes that are measured in the dataset and are in Geneformer’s vocabulary.

#### Native output

For scGPT, scFoundation and Geneformer the figures also show a second box, labelled native output, in which the model is scored on its own genes instead of legion’s panel: for scGPT the 2,500 genes given to it for the dataset, for scFoundation the genes of its 19,264-gene vocabulary that are measured in the dataset, and for Geneformer all measured genes in its vocabulary. The targets are computed on the same genes from the full count matrices: the input cell’s counts for sum-pb_1_ and the summed counts of the group’s 128 cells for sum-pb_128_. Profiles are renormalized to sum to one over the genes scored. Because MSE is averaged over genes of a profile that sums to one, it becomes smaller as the number of genes grows, so MSE values of native output boxes are not comparable with those of the other boxes.

#### scVI

We fitted scVI transductively, separately for each dataset, on the same cells that are evaluated (up to 256 per dataset, at least 76), without a held-out split. We trained for 400 epochs without early stopping. The outputs were denoised profiles fixed to library size of 1.0. Cells with zero total counts are skipped and assigned an all-zero output.

#### MAGIC

Likewise, we fitted MAGIC transductively on the evaluated cells of each dataset. We performed a depth-normalization and a square root transform for variance stabilization. We run MAGIC configured at 15 nearest neighbors, except when there are fewer than 45 cells in the datasets, in which case we use max(2, ⌊ *n*_cells_*/*3 ⌋), and a diffusion time of 3. The output is inverse-transformed back into profile space. As with scVI, cells with zero total counts are skipped and assigned an all-zero output.

### 4.4 Differential Gene Expression Quality Analysis

#### Overview

The design of this differential gene expression analysis (DEA) is tailored to this article’s use case, which is to compare sum-pseudobulking and legion-pseudobulking at *n* number of cells per donor and *m* donors per condition for two conditions (two cell types). This analysis produces a grid of values at varying combinations of (*n, m*) pertaining to the difference in the agreement of a DEA using legion-pseudobulking instead of sum-pseudobulking for *n* number of cells per donor and *m* donors per cell type. We use a matched donor setup where donors appear for both cell types at the same time so that the same batch effects appear on both conditions, eliminating the need to account for these.

We perform a reference differential expression analysis between two cell types as conditions with high-cell count pseudobulks and high number of donors (relative to lower quality conditions for sum-pseudobulking and model-pseudobulking). This results in reference log fold changes (LFCs) which are then averaged over the donors to obtain one reference LFC.

#### LFC computation

We construct the log fold change estimate LFC using the specified estimator in Equation 4 where it uses the depth normalization *η*(·) in Equation 3 where *D* = 10^4^ is a fixed depth and *c* = 10^*−*2^ is a pseudocount.

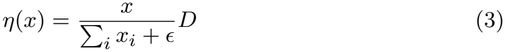

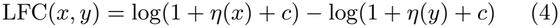

To measure the agreement of DEA using either scheme (sum-pseudobulking or legion-pseudobulking), we measure the scheme’s Lin’s concordance correlation coefficient (CCC)[40], Equation 5, of the scheme’s LFC to the reference LFC. We then compute Δ as the difference in DEA agreement of legion-pseudobulking and sum-pseudobulking as demonstrated in Equation 8.

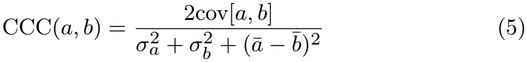

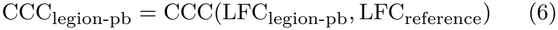

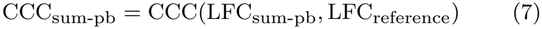

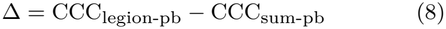

#### Construction of the Reference LFC

We construct a reference pool of donors *R* from the pool of all donors *U* . For Tier 1 (cell type pairs with fewer than 32 matched donors), each replicate draws a random subsample of max(*m*_max_, round(0.8*M* )) of the *M* matched donors, where *m*_max_ is the largest donor count in the grid; this subsample is both the reference pool *R* and the pool *P* that the non-reference DE draws from (*R* = *P* ), so Tier 1 measures how well a smaller draw reconstructs the answer of the donors it was drawn from. For Tier 2 (32 or more matched donors), the reference pool *R* is a held-out pool, where a pool *P* is where non-reference DE analysis draws from where *U* = *P*∪ *R* and *P*∩ *R* = ∅. To do this, we randomly permute the *M* matched donors each replicate and assign the first half to *R* and the remaining half to *P* (i.e. |*R*| = ⌊*M/*2⌋, |*P*| = *M*− |*R*| ), so that *R* and *P* are disjoint and re-drawn independently every replicate. To construct the reference LFC, we use the reference pool to obtain several LFCs, and their mean is the reference LFC. Each donor contributes one group of 128 cells per cell type. The order of the 128 cells within each group is shuffled once with a fixed seed and then kept for all replicates, so sum-pb_*n*_ and legion-pb_*n*_ always use the first *n* cells of that order; the 150 replicates therefore resample donors (and, for Tier 2, the split into *R* and *P* ), not cells. LFCs and the CCC are computed only on genes whose mean raw counts in the reference, summed over the two cell types, are at least 1. The 95% interval used for a verdict is the 2.5th to 97.5th percentile of Δ over the replicates.

#### Attenuation

Regardless of the CCC, we fit an origin-constrained OLS slope of each scheme’s LFC against the reference LFC 9; a slope below 1 represents an underestimation of the effect size. We raise an *attenuation flag* if legion-pb attenuates more than sum-pb by a difference of 0.05 in slope.

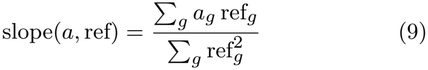

### 4.5 GSEA Pathway

We ran the Hallmark GSEA for pathways with at least 3 member genes present in our gene panel (43 pathways with a median of 10 member genes; 40 to 43 of them are present in a given test dataset) on both legion-pb and sum-pb at various numbers *n* of cells, on 64 groups per dataset. Before GSEA, every profile (legion-pb, sum-pb and the reference) is normalized to sum to 1, scaled to 10^4^ and transformed with log(1 + *x*), so that all three are on the same scale. We then scored each scheme by its agreement with a reference, 128-cell sum-pb computed on the same groups. We report the median Pearson correlation of enrichment scores to the references and also the mean fraction of the reference’s top-5 enriched pathways recovered in the respective scheme’s own top-5. We use a bootstrapping strategy[48] of 1, 000 resamples and show 95% confidence intervals.

In Supplementary Table 7 we detail these pathways.

### 4.6 Model Architecture

The model is made by stacking several layer blocks of identical architectures as shown in Figure A9. For clarity and depth in explanation, we provide the detailed explanation following the model-pseudobulking of a set of profiles *P* with *n* sc-profiles with the query profile being *p*_*n*_ ∈ *P* . The query profile serves as the profile to be corrected given the set *P* . Unlike many sc-profile models, each layer block works on the profiles and outputs profiles, instead of cell/gene embeddings. In this way, we can view the model as transforming the query profile in several steps; we use 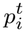 to denote the *i*-th profile on layer block index *t* ∈ {0, 1, …, *T }*where *t* = 0 denotes the input stage. We provide the high level intuition of the architecture here and give the detailed explanations in the sections that follow. A layer block *l*_*t*_ takes a query profile 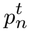and calculates two vectors: (1) a convex sum *A*_*t*_(*p*_*n*_, *P* ) of profiles in *P* that serves to put information to the query; and (2) a drift vector *δ*_*t*_(*p*_*n*_) that serves to give the query information it cannot get from the previous. The encoder that the layer block uses also produces embedding vectors and are also used in the loss function.

Each profile is represented by its direction vector *r* and magnitude *m*. The model’s input is a set *P* of profiles *p*_*i*_ with associated direction *r*_*i*_ and *m*_*i*_, where *i* ∈ {1, 2, …, *n}* where we specify *i* = *n* as the query profile to be corrected. The main unit of transformation of the model is its layer block which evolves *p*_*n*_ over the course of several blocks. We use an embedding dimension of *d* = 512 and *T* = 4 layer blocks.

#### 4.6.1 Layer Block

##### Layer Block Overview

The layer block calculates the drift vectors 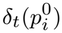 for each profile in *P* and 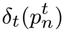 for the query profile. These drift vectors are then used for calculating the aggregation vector 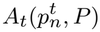.

##### Aggregation Vector

The aggregation vector 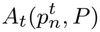 takes a convex sum of *P* based on the drift vectors in *P* relative to the drift vector 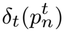 of the query profile; specifically, we use Equation 14 to compute attention weights *a*_*i*_ for each *p*_*i*_ using the query embeddings and key embeddings that are affine transformations of their respective drift vectors; gradients from the attention logits are not propagated into the drift vectors through these projections (stop-gradient). These are shown in Equations 10-11.

The logits for the attention is composed of two components: 1) the cosine of the angle between query and key embedding and 2) the mass for the key profile. These are weighted by a learnable *τ*_*t*_, parameterized as *τ*_*t*_ = softplus(*θ*_*t*_) with *θ*_*t*_ initialized to 0.55 (so *τ*_*t*_ ≈1.01 at initialization), and a learnable *β*_*t*_ initialized to 1.0. The attention weights are the softmax of the logits. These are described in Equations 12 and 13.

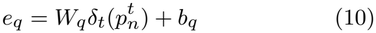

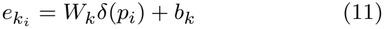

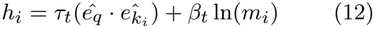

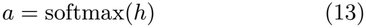

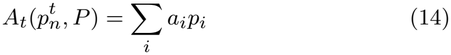

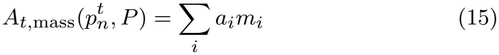

##### Drift Vector

The drift vector is computed via an encoder detailed in Section 4.6.2.

##### Evolving the query profile

The aggregation vector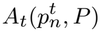 and the drift vector of the profile 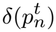 are then used to evolve the query profile into 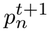. To do this, the direction 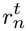is modified and its mass 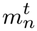 as follows.

The direction is modified adding scaled versions of the aggregation profile and the drift vector: scaled by learnable scales, 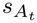 and 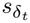 respectively.

The scale for the aggregation profile is initialized so that it is *n/*10 and the scale for the drift vector is initialized to near 0, specifically (10^*−*5^*/*(10 + *n*)). The direction and mass are evolved as Equations 16 and 17.

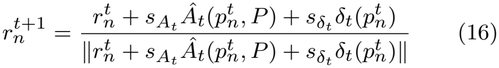

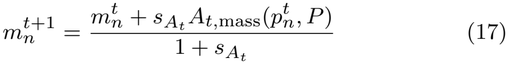

##### Learning the scales

The scale for aggregation 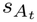 is an exponential of an affine transformation of the log *n* number of cells, using learnable 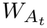 and 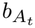as shown in Equation 18. On the other hand, the scale for the drift vector is a product of a learnable scale 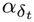 and gate 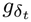 that is a sigmoid of a weighted sum of the logarithms of the *n* number of cells and of the effective number of cells *ñ* that is computed by the inverse participation ratio, and a learnable bias *b*_*g*_ ; the weights are learnable and are denoted as *W*_*n*_ and *W*_*ñ*_. These are shown in Equations 19-21.

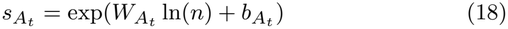

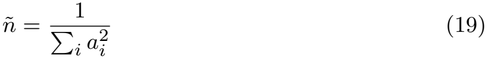

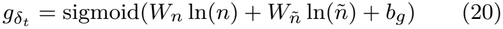

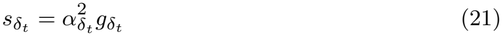

#### 4.6.2 Encoder

Given a profile whose direction vector is *r* ∈ ℝ^G^ and magnitude of *m*, the encoder operates on the vector *q* = *r*× (1 + *af* (*m*)), where *a* is a learnable scalar initialized to 0 (so that *q* = *r* at initialization) and *f* is a learned function that transforms the magnitude into another scale for *r. f* is implemented as a GELU[51]-activated 2 layer MLP (*d* → 1). We compute an embedding vector *v* ∈ ℝ via a learned affine transformation on *q*. Then we compute *z* = *v* + MLP(rms norm(*v*)), with RMS normalization[52], where the learned MLP is a 2-layer GELU activated MLP (*d* + 256 →*d*). *z* then acts as a base embedding to derive several embeddings (cell type embedding, tissue embedding, and disease embedding), each of which is an independent affine transformation of *z*. The implementation also contains batch and donor embedding heads; these receive no training loss and are not used. Lastly a learned 2-layer GELU-activated MLP (*d* + 256 →*G*) with a softplus final activation on *z* is used to produce drift vector *δ*(*r*) for *r* of nonnegative components.

#### 4.6.3 Cross-Attention Transformer Architecture

The previous sections used the perspective of a single query to allow for more detailed discussion and demonstration. Nonetheless, in order to parallelize the training for a varying number of given cells, we have *n* query profiles, one for each size of the given set of profiles. To achieve this, we use a cross-attention transformer architecture[53] where the keys and values come from the original input profiles, while the queries are the *n* query profiles that evolve per layer block. We use a causal attention mask to disallow queries with only 0 *< i < n* from viewing more than *i* cells.

### 4.7 Training

Training is done for 30, 000 steps with an effective batch size of 1024 ×2 by using an accumulated gradients set for 2 accumulation steps before using the mean of gradients to calculate the weight updates. The weight updates are calculated using an AdamW[54] optimizer with a weight decay of 1e-2 where the gradients are clipped to a norm of unity. Parameters are stored in bfloat16. The learnable gating/scaling parameters – *τ*_*t*_, *β*_*t*_, 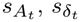 and the mass-blend scale inside the encoder – are excluded from weight decay. The learning rate follows a warmup cosine decay schedule[55] with a linear warmup from 0 to a peak of 8 × 10^*−*4^ over 2, 500 steps then a cosine decay designed to last for 45, 000 steps before laying flat at 8 × 10^*−*5^.

#### 4.7.1 Losses

The loss is composed of several loss components, namely, the profile loss, mass loss, and embeddings losses. Additionally, a regularization loss is added.

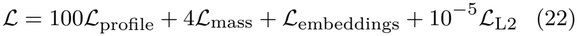

The profile loss ℒ_profile_ is the Hellinger distance of the predicted profiles to the reference profiles.

The mass loss ℒ_mass_ is a gated loss where if the predicted profiles are closer to the reference profiles than the corresponding sum-pseudobulk then it is 0, otherwise it is the MSE of the predicted mass to the mass of the corresponding sum-pb divided by the number of cells in that pseudobulk. Mass here refers to the library size for a profile.

We use a supervised contrastive loss on each of the cell type embeddings, tissue embeddings, and disease embeddings with a temperature of 0.07. We use this for the initial embeddings from the very first layer block’s embeddings and for the final embeddings from the last layer block’s embeddings. We take the sum of all these and divide by 2 to get the average total embeddings loss for the initial and final embeddings: denoted by ℒ_embeddings_.

For the regularization loss, we use a L2 regularization ℒ_L2_ which is the sum of all the squares of the learnable parameters in the model.

## 5 Data

The data comes from the Cell x Gene Project Collections[56]. As this research is focused on blood, we take 3 high quality datasets for blood tissue namely the Human Immune Health Atlas[57], Human CHSPCS[58], and Sound Life cohorts[57] as the main datasets for training. We augment this by using Tabula Sapiens[59] datasets for the training and hold out certain tissues, namely, lung, spleen, and bone marrow. Their collection IDs are specified in Supplementary Table 1.

We select only cells passing certain quality and filtering criteria detailed in Section 5.1.

These cells are then filtered to legion’s panel of genes, detailed in Section 5.2. More details per dataset are given in Sections 5.4 and 5.5.

### 5.1 Quality and Filtering

Quality filtering was applied based on the UMI count, removing those with low UMI count (500-1000 depending on the assay technology), and mitochondrial fraction, removing those with high fractions (10% to 30% depending on tissue). Additionally we only select cell readings with 200-5000 detected genes.

### 5.2 Gene Panel Selection

We only select a handful of genes, 1,024 in total: 764 curated genes (255 transcription factor genes, 131 cytokine genes and 388 CD-surface genes; 10 genes belong to two of these categories), drawn from the HGNC gene groups[60] and the Human Protein Atlas blood atlas[61], and 260 highly variable genes. These highly variable genes are selected on a handful of datasets, namely, the Human Immune Health Atlas, Human CHSPCS (Illumina and Ultima sequencing), and eight Sound Life cohorts (older-adult and young-adult, male and female, CMV-positive and CMV-negative). To identify the highly variable genes, we rank the candidate gene panel by a mean-variance-trend-corrected (loess-fit) normalized variance[62, 63] computed from raw counts (subsampled to at most 500 pseudobulk-replicate-group rows per dataset for memory reasons), pooling cells across the datasets above, and take the top-ranked genes not already covered by the curated transcription factor/cytokine/CD-surface panel.

### 5.3 Pseudobulk Groups

Pseudobulk groups are determined by matching traits along 6 different properties of each scRNA-seq profile: donor id, assay ontology term id, disease ontology term id, tissue id, cell type ontology term id[64], batch id. We process on a per dataset procedure and group profiles by these 6 properties in groups of 128 cells with groups larger than 128 cells being split up into smaller groups and groups smaller than 128 are discarded.

### 5.4 Training Data

The training data is made up mostly of datasets derived from blood with Tabula Sapiens providing support for other tissues.

Supplementary Table 2 shows each dataset and their descriptions including the tissue, the assay, and number of pseudobulk groups.

One donor per dataset is held out as a validation dataset.

To aid stable and faster training, we preprocess the data, by dividing the magnitude of the profile by the mean profile magnitude of the training dataset.

### 5.5 Testing Data

The testing dataset is comprised, like the training dataset, of mostly blood, but also additionally from tissues that were held out or unseen during training, namely, lung, spleen, bone marrow, saliva (training included salivary gland), ileum, and rectum (training included small and large intestine). The test datasets come from the Asian Immune Diversity Atlas (aida v1 and v2)[65], a COVID-19 atlas (covid blood, lung and saliva)[66], the developing human immune atlas (dev immune bone marrow and spleen)[67], IBDverse (ibdverse blood, ileum and rectum)[68], the Human Lung Cell Atlas (lung atlas)[69], a systemic lupus erythematosus cohort (lupus)[70], a rheumatoid arthritis cohort[71] and the held-out Tabula Sapiens tissues (bone marrow, lung and spleen)[59]. Tabula Sapiens donors contributed several tissues each, so the held-out Tabula Sapiens test tissues can come from donors whose other tissues are in the training data. While some donor overlap with training may therefore occur for these three test sets, every metric is reported separately per dataset, so their results can be read on their own.

Supplementary Table 3 shows each dataset and their descriptions including the tissue, the assay, and number of pseudobulk groups.

## Acknowledgements

We thank our labmates for insightful discussions. This work was supported by JSPS Grant-in-Aid for Challenging Exploratory Research - Grant Number JP25K22833 and JSPS Research on Academic Transformation Areas (A) - Grant Number JP22H05194.

## Declarations

### Data availability

All datasets analysed in this study are publicly available from CELLxGENE Discover[56]. The collection IDs of the training and test datasets are listed in Supplementary Table 1, and the processing steps are described in Section 5.

### Code availability

The model and model weights together with the pertinent code will be made public after peer-review.

## Appendix

**Figure A1.**
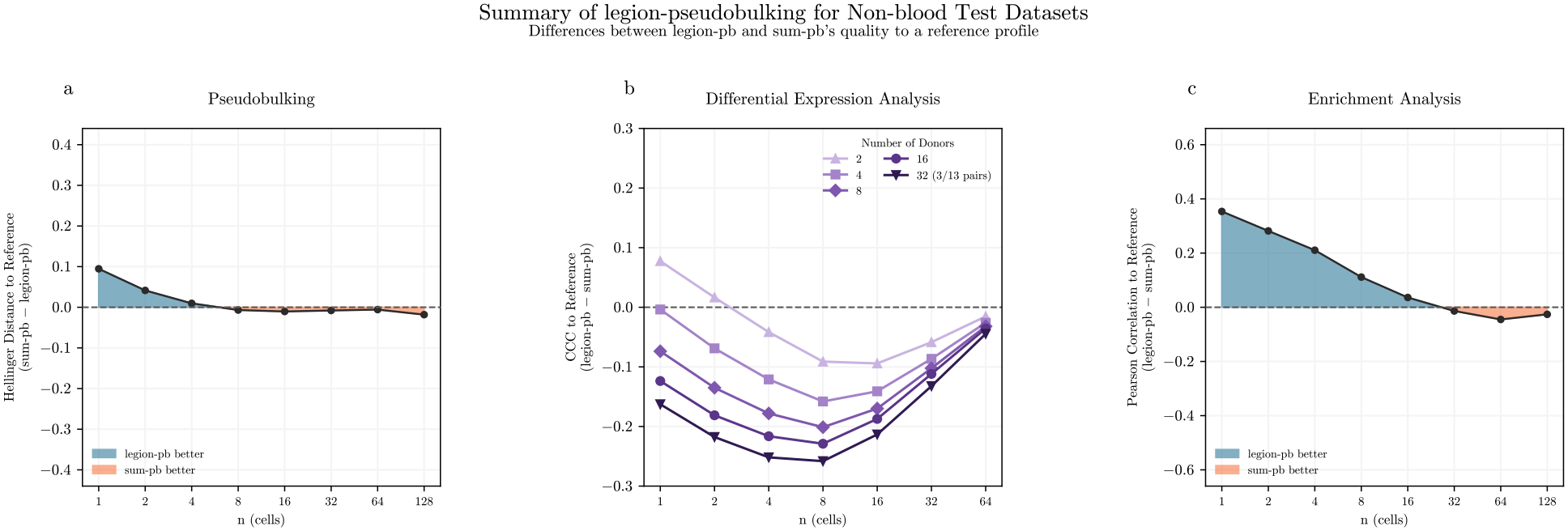
Summary of legion-pseudobulking on the ten non-blood test datasets. Differences between legion-pb and sum-pb against the number of cells *n*, averaged over the non-blood datasets (saliva, lung, gut ileum and rectum, bone marrow and spleen); blue (above zero) favours legion-pb, orange favours sum-pb. **a**, Hellinger distance to the 128-cell sum-pb reference (sum-pb *−* legion-pb). **b**, CCC gain on differential expression (legion-pb *−* sum-pb), one line per number of donors *m* (2 to 32, light to dark purple), averaged over the 13 non-blood cell type pairs; *m* = 32 requires at least 64 matched donors, because these pairs split their donors in half between the reference and the draws, and only 3 of the 13 pairs (all from ibdverse ileum) have that many, so the *m* = 32 line averages those 3. **c**, median Pearson correlation of Hallmark enrichment scores (legion-pb *−* sum-pb). The blood counterpart is Figure 2.

**Figure A2.**
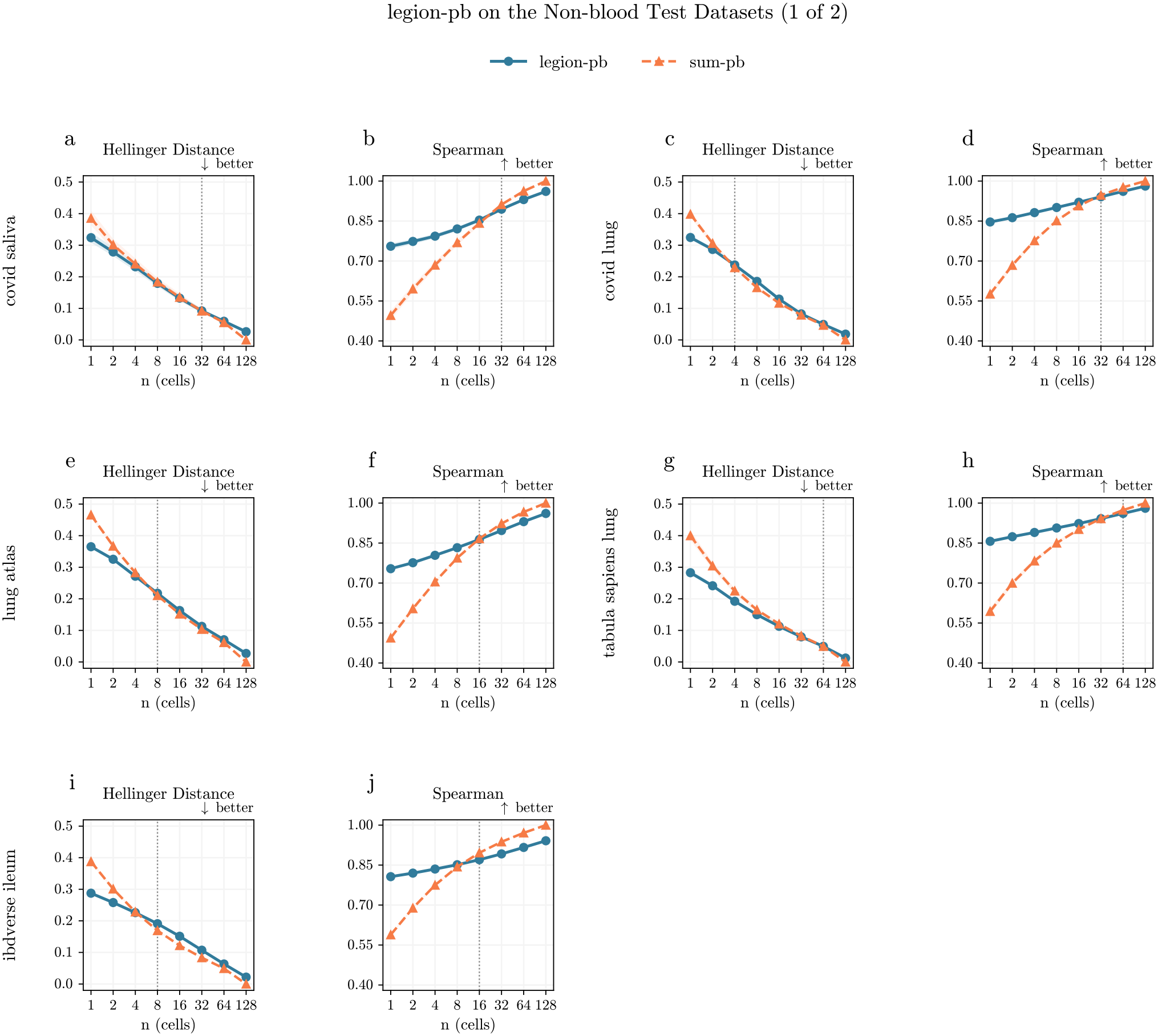
Pseudobulking agreement of legion-pb and sum-pb on the non-blood test datasets (1 of 2). Two datasets per row, two panels per dataset (**a, b**: covid saliva; **c, d**: covid lung; **e, f** : lung atlas; **g, h**: tabula sapiens lung; **i, j**: ibdverse ileum). Hellinger distance in **a, c, e, g, i**; Spearman correlation in **b, d, f, h, j**; both to the 128-cell sum-pb reference against the number of cells *n*. Shaded bands are bootstrap 95% confidence intervals of the mean; the dotted vertical line marks the crossover, the smallest tested *n* at which the mean of sum-pb is as good as or better than that of legion-pb (sum-pb equals the reference at *n* = 128 by construction, so a line at 128 means legion-pb is better at every smaller tested *n*; a line at *n* = 1 means sum-pb is never worse). Layout as in Figure 3.

**Figure A3.**
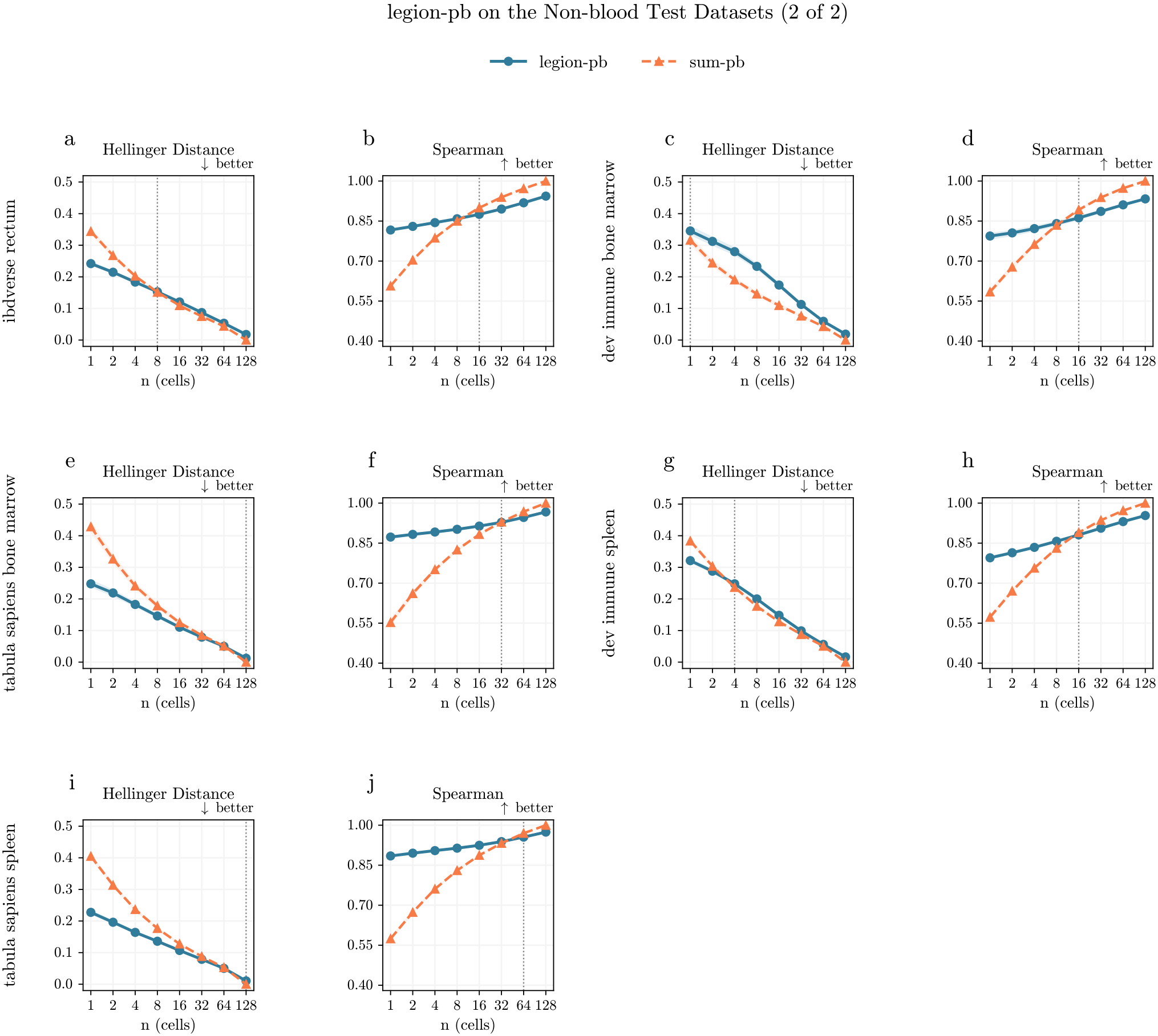
Pseudobulking agreement of legion-pb and sum-pb on the non-blood test datasets (2 of 2). Two datasets per row, two panels per dataset (**a, b**: ibdverse rectum; **c, d**: dev immune bone marrow; **e, f** : tabula sapiens bone marrow; **g, h**: dev immune spleen; **i, j**: tabula sapiens spleen). Hellinger distance in **a, c, e, g, i**; Spearman correlation in **b, d, f, h, j**; both to the 128-cell sum-pb reference against the number of cells *n*. Shaded bands are bootstrap 95% confidence intervals of the mean; the dotted vertical line marks the crossover, the smallest tested *n* at which the mean of sum-pb is as good as or better than that of legion-pb (sum-pb equals the reference at *n* = 128 by construction, so a line at 128 means legion-pb is better at every smaller tested *n*; a line at *n* = 1 means sum-pb is never worse). Layout as in Figure 3.

**Figure A4.**
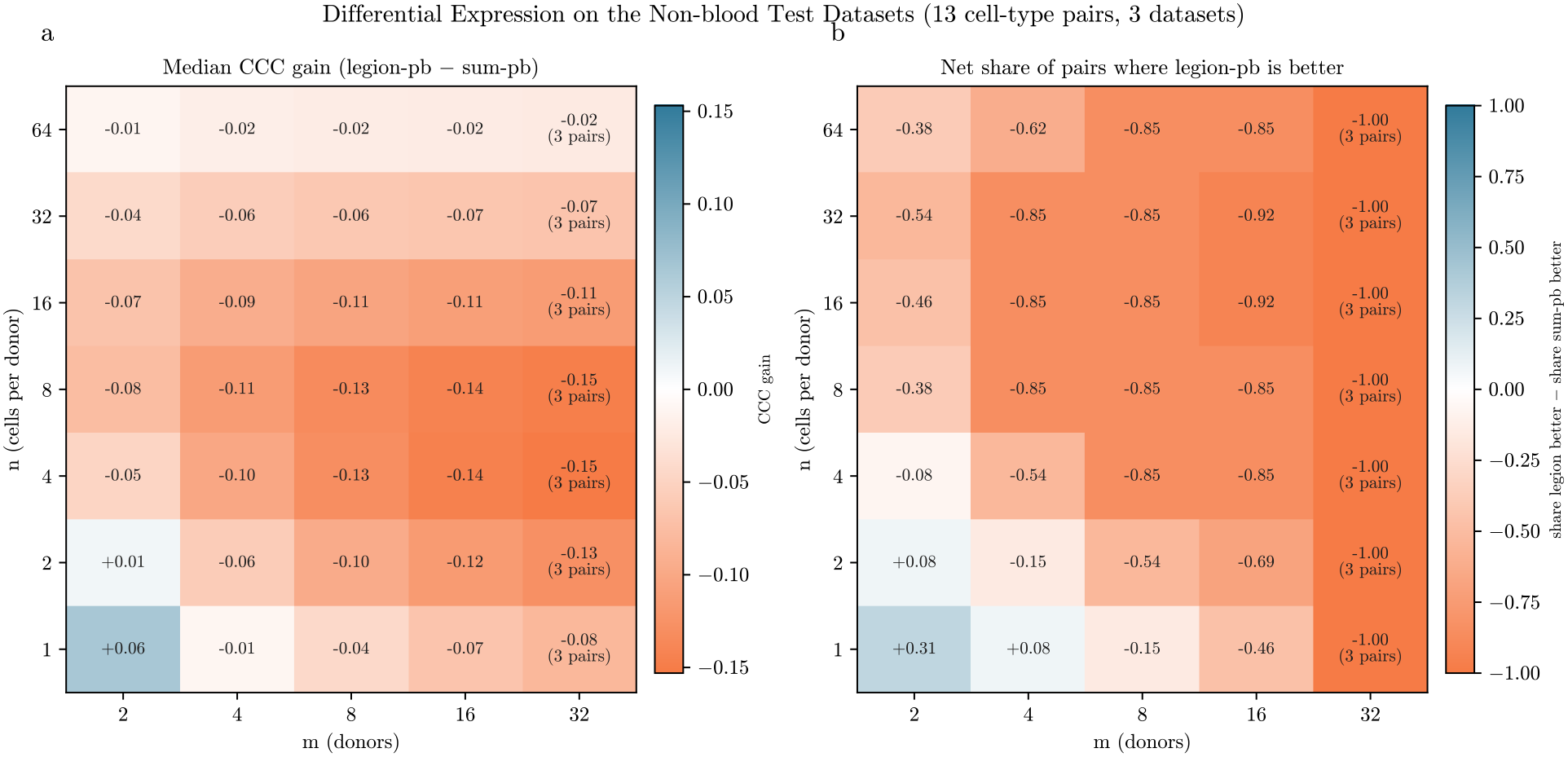
Differential expression agreement on the non-blood test datasets. 13 cell type pairs from ibdverse ileum, ibdverse rectum and lung atlas; each grid cell is a DE run with *n* cells per donor and *m* donors. **a**, median over pairs of the CCC gain (legion-pb *−* sum-pb) relative to the reference DE. **b**, share of pairs where legion-pb is significantly better minus share where sum-pb is significantly better; blue favours legion-pb, orange favours sum-pb. Significance and layout as in Figure 4; only 3 of the 13 pairs (all from ibdverse ileum) have the 64 matched donors that *m* = 32 requires under the half split.

**Figure A5.**
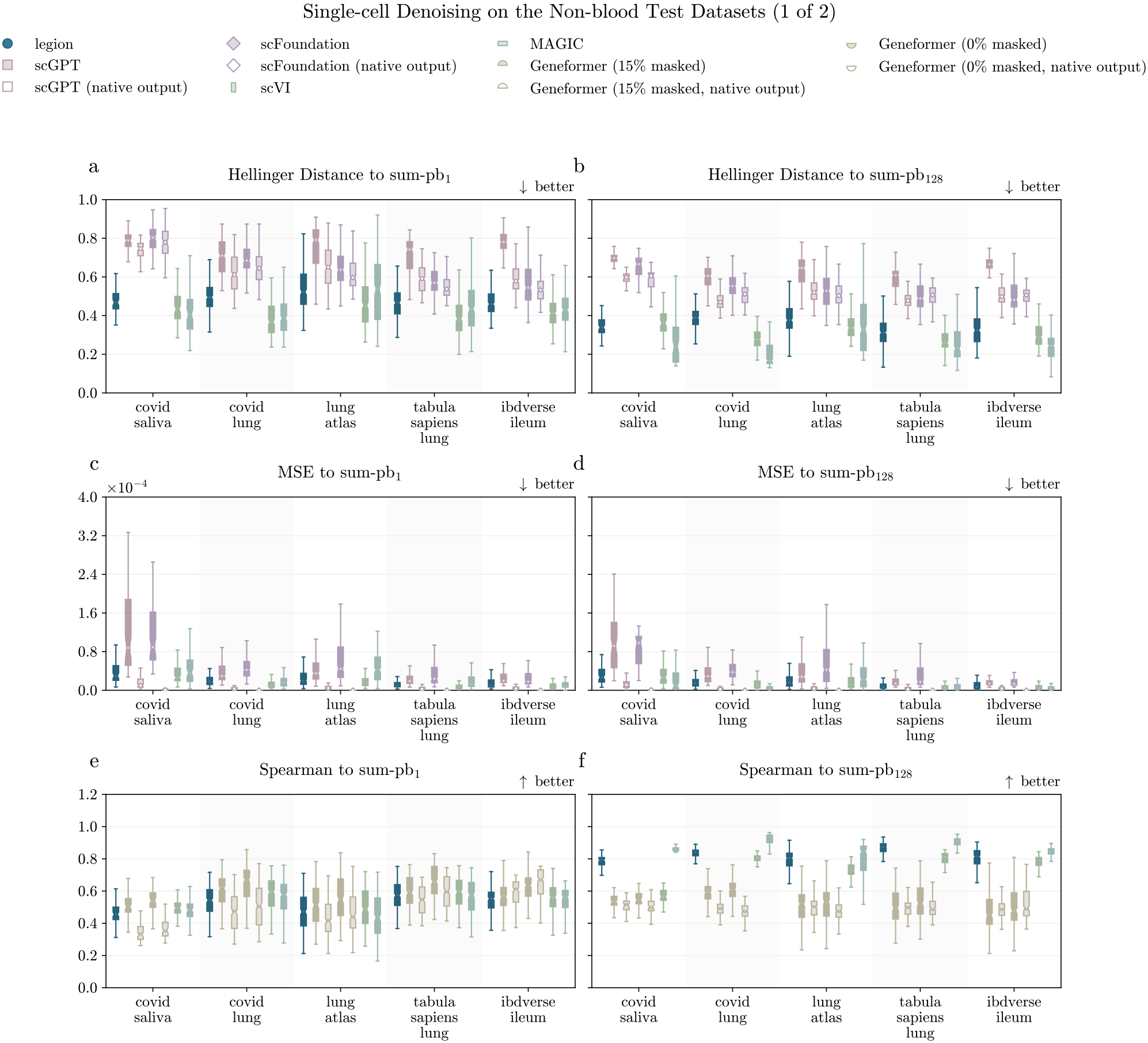
Zero-shot single-cell denoising on the non-blood test datasets (1 of 2). Datasets: covid saliva, covid lung, lung atlas, tabula sapiens lung and ibdverse ileum. **a, c, e**: Hellinger distance, MSE and Spearman correlation to the cell itself (sum-pb_1_); **b, d, f** : the same to its 128-cell group (sum-pb_128_). Boxes show the median (notch: approximate 95% confidence interval of the median) and interquartile range, whiskers extend to 1.5 times the interquartile range, outliers are not drawn. Each box summarizes up to 256 cells per dataset (at least 76), the first cell of each pseudobulk group. Methods, colours and native-output boxes as in Figure 5.

**Figure A6.**
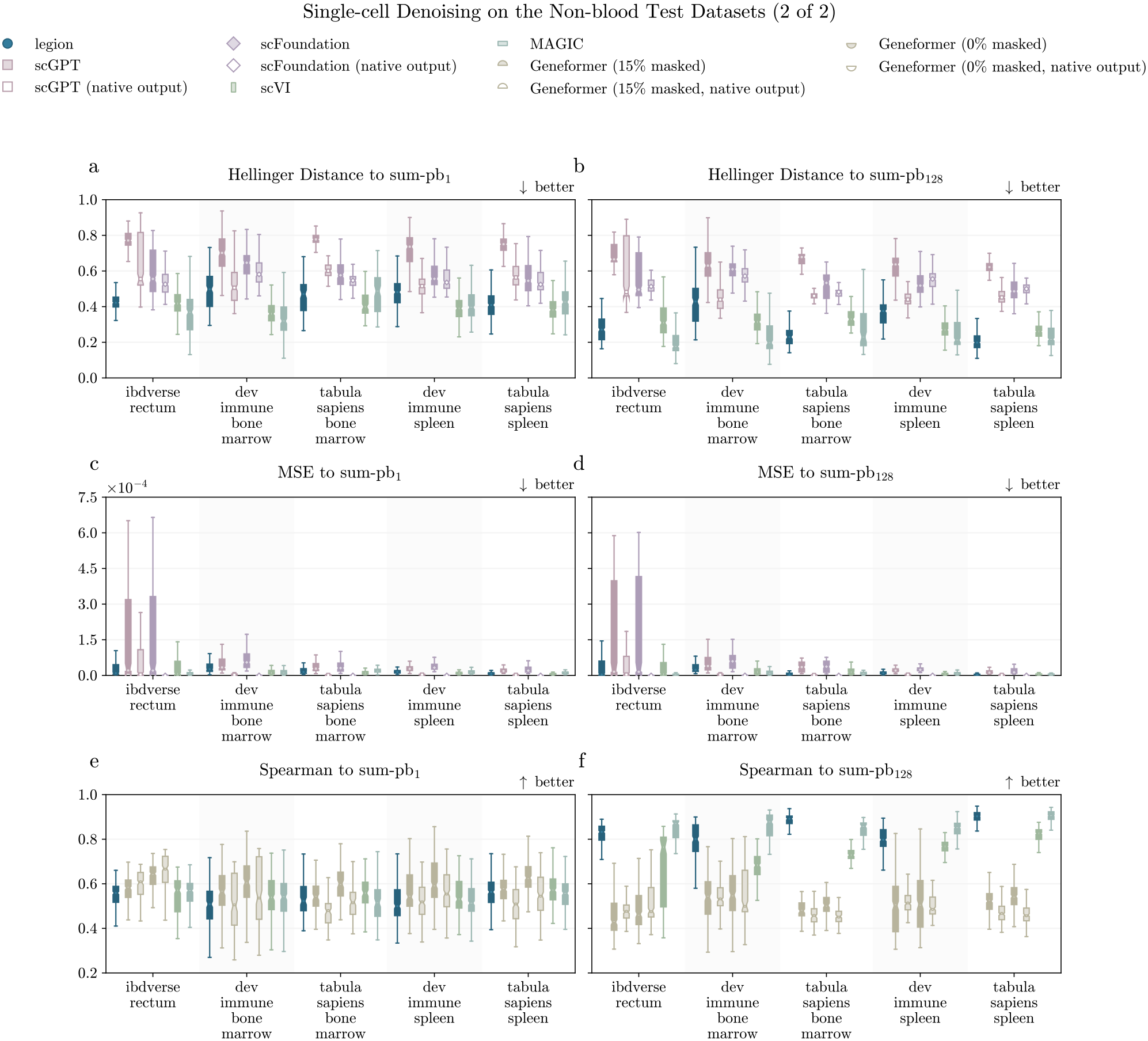
Zero-shot single-cell denoising on the non-blood test datasets (2 of 2). Datasets: ibdverse rectum, dev immune bone marrow, tabula sapiens bone marrow, dev immune spleen and tabula sapiens spleen. **a, c, e**: Hellinger distance, MSE and Spearman correlation to the cell itself (sum-pb_1_); **b, d, f** : the same to its 128-cell group (sum-pb_128_). Boxes show the median (notch: approximate 95% confidence interval of the median) and interquartile range, whiskers extend to 1.5 times the interquartile range, outliers are not drawn. Each box summarizes up to 256 cells per dataset (at least 76), the first cell of each pseudobulk group. Methods, colours and native-output boxes as in Figure 5.

**Figure A7.**
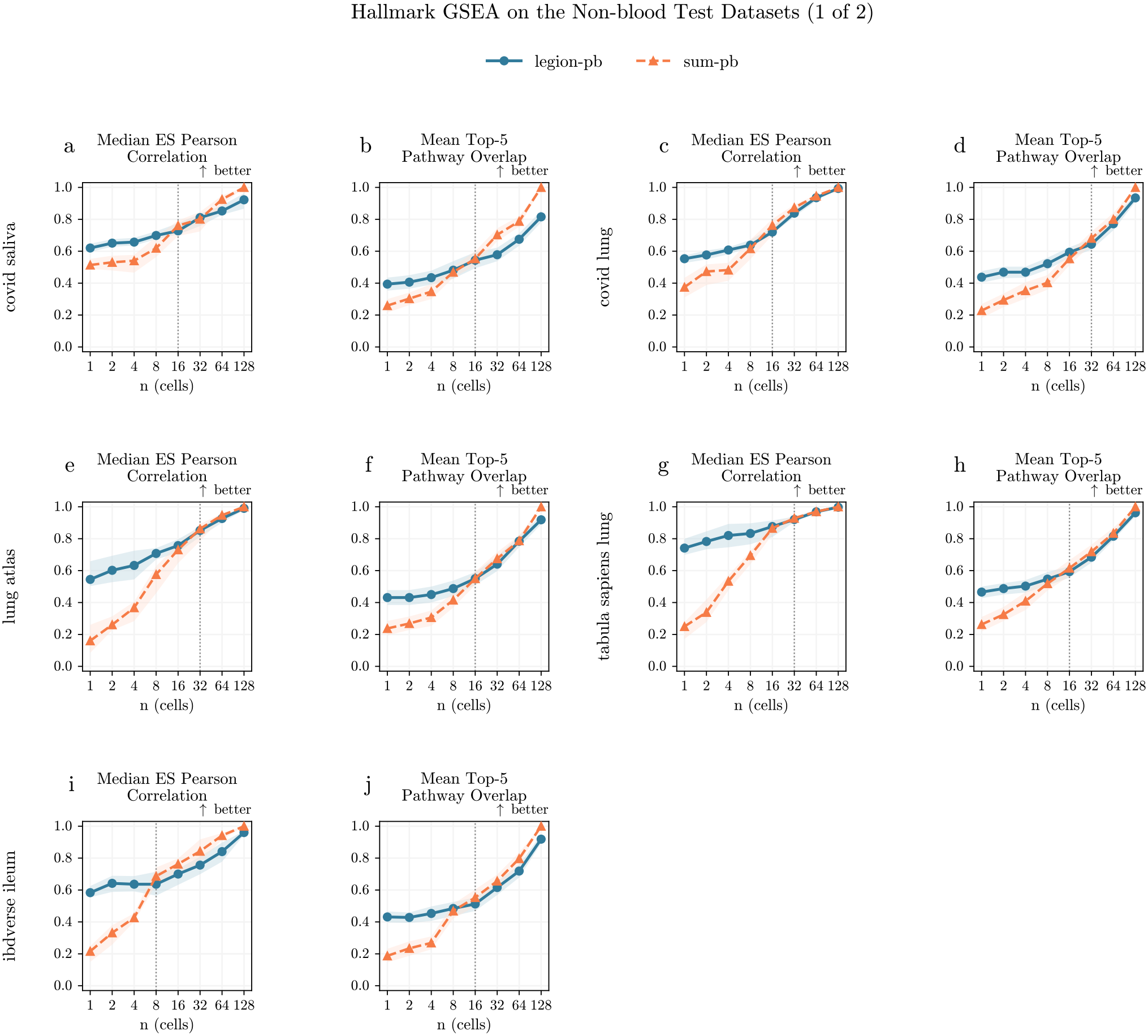
Hallmark GSEA agreement of legion-pb and sum-pb on the non-blood test datasets (1 of 2). Two datasets per row, two panels per dataset (**a, b**: covid saliva; **c, d**: covid lung; **e, f** : lung atlas; **g, h**: tabula sapiens lung; **i, j**: ibdverse ileum). Median Pearson correlation of per-pathway enrichment scores (ES) in **a, c, e, g, i**; mean top-5 pathway overlap in **b, d, f, h, j**; both with the 128-cell sum-pb reference against the number of cells *n*. Shaded bands are bootstrap 95% confidence intervals; the dotted vertical line marks the crossover, the smallest tested *n* at which the mean of sum-pb is as good as or better than that of legion-pb (sum-pb equals the reference at *n* = 128 by construction, so a line at 128 means legion-pb is better at every smaller tested *n*; a line at *n* = 1 means sum-pb is never worse). Layout as in Figure 6.

**Figure A8.**
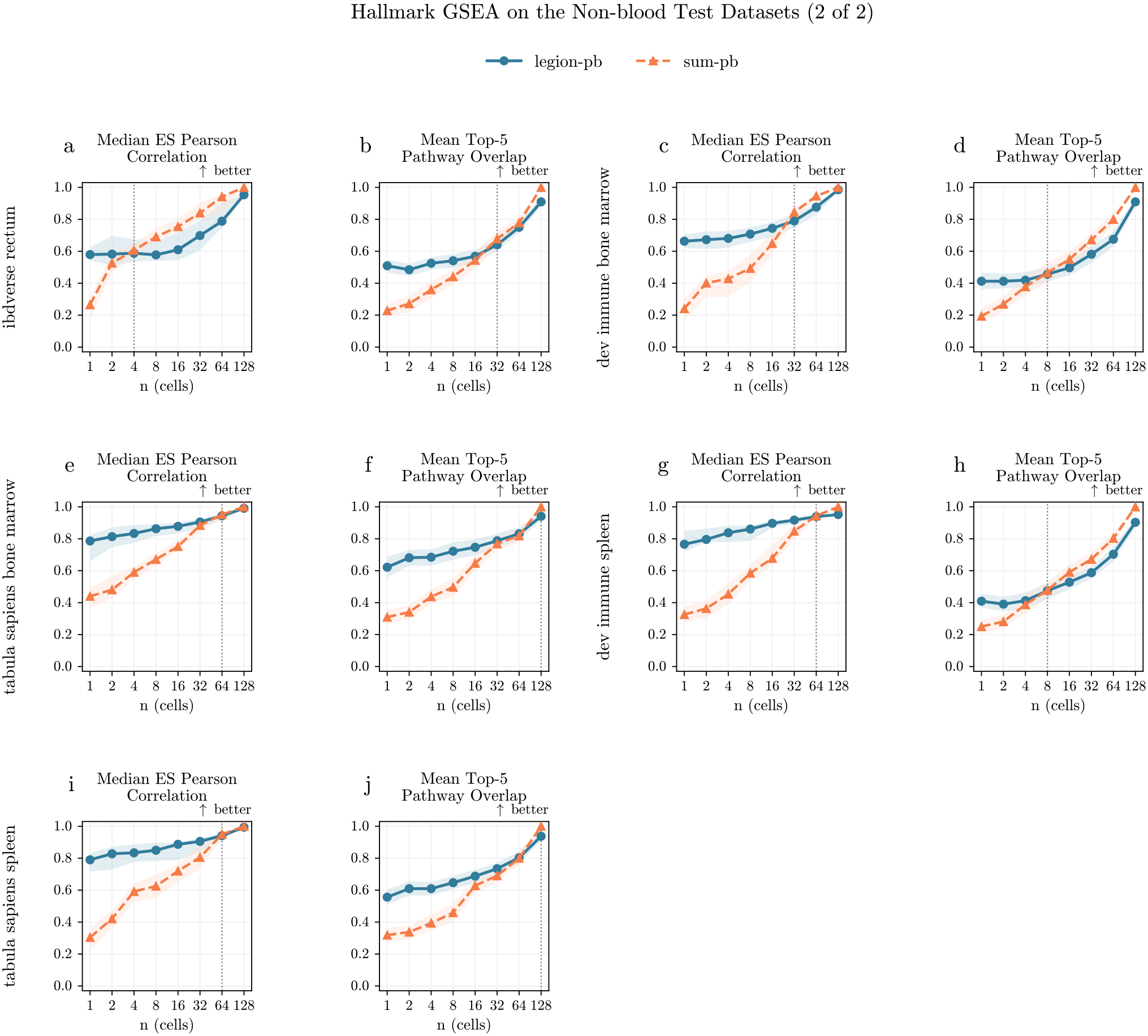
Hallmark GSEA agreement of legion-pb and sum-pb on the non-blood test datasets (2 of 2). Two datasets per row, two panels per dataset (**a, b**: ibdverse rectum; **c, d**: dev immune bone marrow; **e, f** : tabula sapiens bone marrow; **g, h**: dev immune spleen; **i, j**: tabula sapiens spleen). Median Pearson correlation of per-pathway enrichment scores (ES) in **a, c, e, g, i**; mean top-5 pathway overlap in **b, d, f, h, j**; both with the 128-cell sum-pb reference against the number of cells *n*. Shaded bands are bootstrap 95% confidence intervals; the dotted vertical line marks the crossover, the smallest tested *n* at which the mean of sum-pb is as good as or better than that of legion-pb (sum-pb equals the reference at *n* = 128 by construction, so a line at 128 means legion-pb is better at every smaller tested *n*; a line at *n* = 1 means sum-pb is never worse). Layout as in Figure 6.

**Figure A9.**
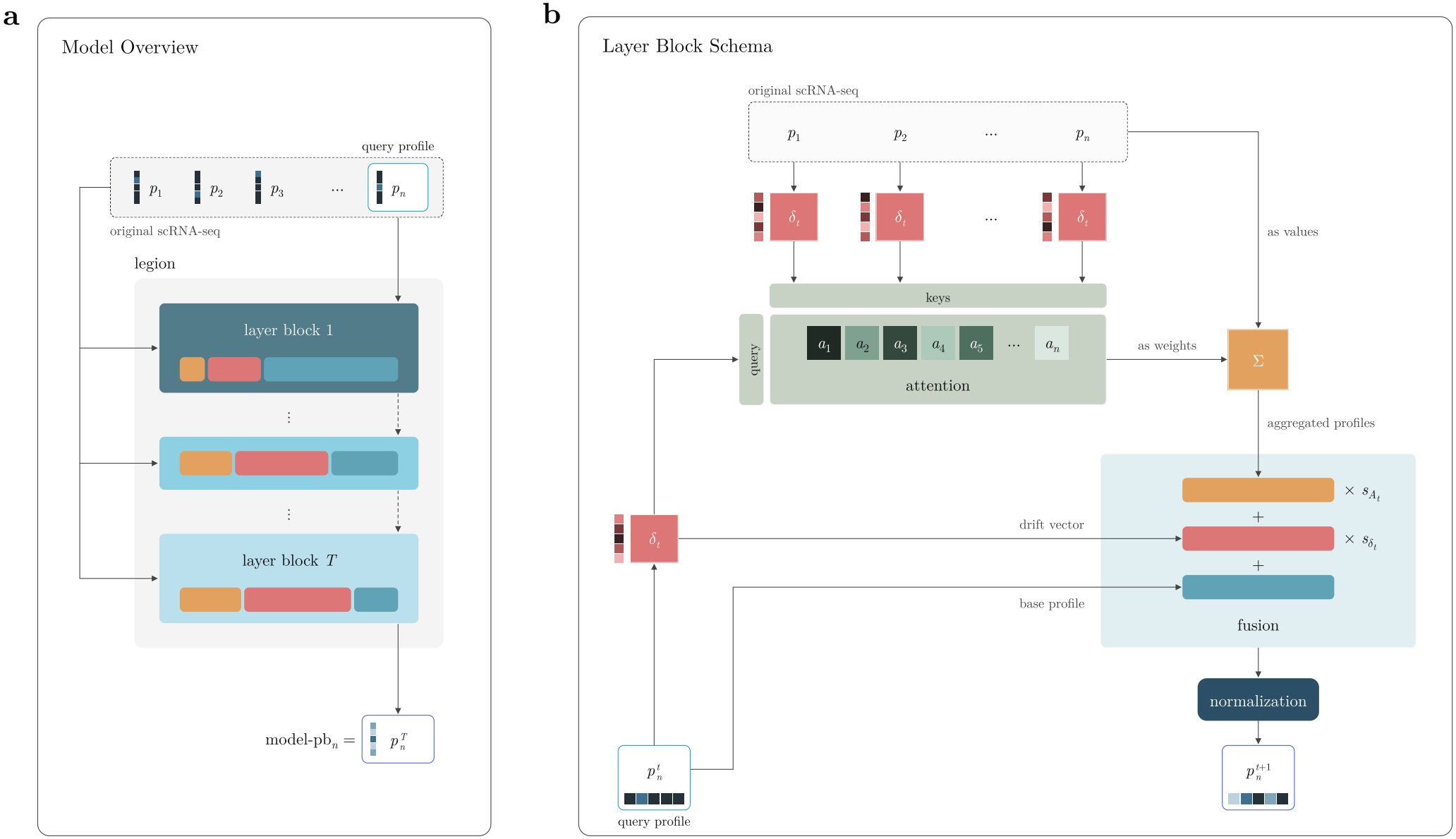
Model architecture of legion. **a**, model overview. The input scRNA-seq profiles *p*_1_, …, *p*_*n*_, the last of which (*p*_*n*_) is the query profile, pass through *T* layer blocks; the output of the last block, 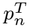, is legion-pb_*n*_. **b**, layer block *t*. The drift module *δ*_*t*_ maps each input profile to a key and the current query profile 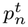 to a query and a drift vector. The attention weights *a*_1_, …, *a*_*n*_ between the query and the keys weight the original profiles (the values) into an aggregated profile. Fusion adds the aggregated profile scaled by 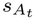, the drift vector scaled by 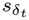, and the base profile 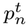; normalization of the sum gives 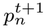.

